# Joint single-cell profiling of DNA methylation, chromatin accessibility, and 3D genome architecture reveals pervasive and context-dependent epigenetic concordance across long-range contacts

**DOI:** 10.64898/2026.12.05.770534

**Authors:** Hailu Fu, Jiayan Yoshii Ma, Mark Youngblood, Zhengyue Li, Eric L. Tong, Mateo Gomez, Alice Yan, Feng Yue, Li Wang, Yaping Liu

## Abstract

Genome folding brings distant loci into proximity, but whether they share epigenetic states within individual cells remains unclear. We introduce scNOMe-HiC, which jointly profiles DNA methylation, chromatin accessibility and 3D genome in single nuclei, measuring both epigenetic marks at contact ends. The method reproduces bulk profiles and resolves cell populations in cell lines, frozen mouse cortex and primary meningiomas. Joint integration better recovers copy-number-defined meningioma populations than individual modalities. Concordance of both epigenetic marks declines with genomic distance at short ranges, yet contacting loci exhibit excess concordance relative to matched controls from 10 kb to 10 Mb, with stronger effects for accessibility. Accessibility concordance is elevated in nearly all cortical nuclei, while regional patterns vary across cell types and are enriched near promoters. Allele-resolved analyses reveal mosaic X inactivation and active-X-like epigenetic states at escape genes despite inactive-X-like folding. Together, scNOMe-HiC reveals pervasive, context-dependent epigenetic coordination across contacts in single-cells.

## Introduction

The three-dimensional (3D) organization of the genome brings distant genomic loci into spatial proximity, establishing a structural framework for gene regulation and cellular identity.^1,2^ Within this architecture, DNA methylation and chromatin accessibility provide complementary information about local chromatin states and the regulatory potential of cis-regulatory elements.^3,4^ Chromatin accessibility reflects the exposure of genomic DNA to regulatory factors, whereas DNA methylation contributes to gene regulation in a context-dependent manner.^5,6^ Importantly, these epigenetic states are not independent across the genome: neighboring CpGs frequently exhibit correlated methylation, and regulatory elements can display coordinated changes in chromatin accessibility.^7,8^ These coordinations along the linear genome raises a broader question of whether epigenetic states are also coordinated between genomically distant loci brought into spatial proximity by chromatin folding. Unlike physical chromatin contacts, which establish spatial proximity, epigenetic concordance reflects the extent to which contacting loci share methylation or accessibility states. Such concordance provides insights into how long-range chromatin interactions are associated with regulatory coordination between enhancers and promoters, the organization of active and repressed chromatin domains, and the relationship between chromatin architecture and cell identity. We and others have demonstrated epigenetic concordance between distal interacting loci,^9–11^ while the recently developed CHARM technology further revealed spatial clustering of accessible chromatin within reconstructed 3D genomes of individual cells.^12^ However, because chromatin contacts preferentially occur between regions sharing genomic and chromatin features, observed epigenetic similarity may reflect their shared genomic context rather than additional concordance associated with physical contacts. The prevalence of such excess concordance within individual cells, its relative strength across DNA methylation and chromatin accessibility, and its dependence on chromatin environment remain incompletely understood.

Recent advances in single-cell multiomics have enabled increasingly comprehensive characterization of epigenetic regulation and 3D genome organization. Single-cell NOMe-seq enables joint profiling of DNA methylation and chromatin accessibility,^13^ whereas scMethyl-HiC and sn-m3C-seq simultaneously measure DNA methylation and chromatin conformation changes.^10,14^ More recently, ChAIR and scHiCAR have integrated chromatin accessibility, 3D genome organization and gene expression in individual cells.^15,16^ CHARM further expanded these capabilities by simultaneously profiling chromatin conformation changes, histone modifications, chromatin accessibility and gene expression, enabling comprehensive investigation of spatial genome regulation at single-cell resolution.^12^ We previously developed bulk NOMe-HiC to simultaneously profile DNA methylation, chromatin accessibility and 3D genome contacts on the same DNA molecules, revealing coordinated accessibility between spatially proximal genomic regions.^11^ Similarly, 3DRAM-seq enables joint measurement of these three modalities in cell populations.^17^ However, although these bulk approaches measure both epigenetic marks on individual chromatin-contact molecules, they cannot resolve cell-to-cell variation, whereas existing single-cell methods do not jointly measure endogenous CpG methylation and GpC accessibility at both ends of individual chromatin contacts (**Supplementary Table 1**). This limitation has prevented direct characterization of the prevalence, heterogeneity and chromatin-state dependence of contact-linked epigenetic concordance within individual nuclei.

Here, we introduce scNOMe-HiC, which simultaneously profiles DNA methylation, chromatin accessibility and 3D genome contacts in individual nuclei, enabling both epigenetic marks to be measured at both ends of informative contacts. We demonstrate its performance in human cell lines, frozen mouse cortex and primary meningiomas, showing that joint integration of all three modalities better recovers copy-number-defined meningioma populations than individual modalities. Using within-cell and across-cell controls matched for genomic distance and location, we find that methylation and accessibility concordance decline with increasing distance at short ranges, yet contacting loci exhibit excess concordance from 10 kb to 10 Mb, with stronger effects for accessibility. Long-range accessibility concordance is detected in nearly all cortical nuclei, with preferentially co-open states in active chromatin and co-closed states in repressed chromatin. Although overall concordance is similar across cortical cell types, its genomic distribution varies among populations, with cell-type-variable regions enriched near promoters. Finally, allele-resolved single-cell analyses of X-chromosome inactivation reveal mosaic inactivation and active-X-like epigenetic states at escape genes despite inactive-X-like chromosome folding. Together, these findings establish scNOMe-HiC as a framework for investigating epigenetic concordance across the 3D genome within individual nuclei.

## Results

### scNOMe-HiC enables simultaneous profiling of DNA methylation, chromatin accessibility and 3D genome contacts in single nuclei

We developed scNOMe-HiC by extending our previously described bulk NOMe-HiC approach for single-nucleus profiling (**Fig. 1a**). The workflow combines *in situ* chromatin crosslinking, restriction enzyme digestion and proximity ligation with exogenous GpC methyltransferase labeling. Following ligation and labeling, individual nuclei are isolated by fluorescence-activated cell sorting, subjected to bisulfite conversion, library preparation, and subsequently sequenced. This strategy preserves physical linkage between interacting DNA fragments while measuring endogenous CpG methylation (HCG, where H = A, C or T) and GpC-based chromatin accessibility (GCH) at informative ends of the same contact molecule.

**Figure 1.**
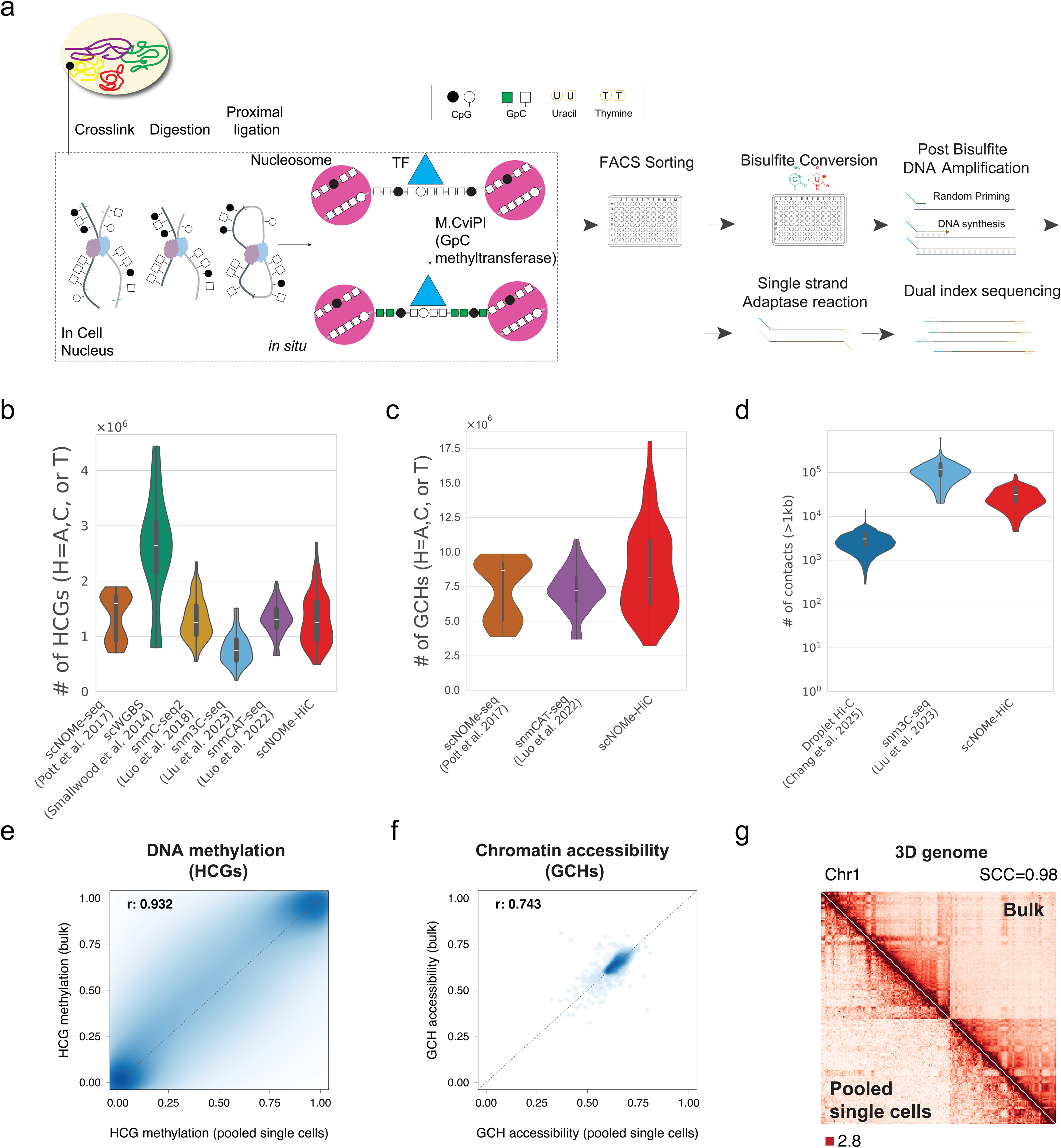
scNOMe-HiC simultaneously profiles DNA methylation, chromatin accessibility and 3D genome organization in single nuclei. a, Schematic overview of the scNOMe-HiC workflow. b-d, Comparison of per-cell genomic coverage between scNOMe-HiC and previously published single-cell methods. Violin plots show the number of informative HCG sites per cell (b), informative GCH sites per cell (c) and chromatin contacts spanning more than 1 kb per cell (d). The methods compared in each panel are indicated on the X axis. e, Concordance of DNA methylation profiles between pooled scNOMe-HiC single cells and bulk NOMe-HiC, measured at HCG sites (Pearson’s r = 0.932). f, Concordance of chromatin accessibility profiles between pooled scNOMe-HiC single cells and bulk NOMe-HiC, quantified using GCH accessibility in 250kb bins (Pearson’s r = 0.743). g, Comparison of chromosome 1 contact maps generated from bulk NOMe-HiC (upper triangle) and pooled scNOMe-HiC single cells (lower triangle). The two contact maps show highly concordant chromatin organization (stratum-adjusted correlation coefficient, SCC = 0.98).

We first evaluated the assay performance in the human B-lymphoblastoid cell line GM12878. Among 180 nuclei that passed quality control, scNOMe-HiC recovered a median of 4.8 million sequenced fragments per nucleus, with 74.4% uniquely mapped at MAPQ ≥ 30 (**Supplementary Table 2** and **Supplementary Fig. 1a,b**). Median recovery included 1.2 million informative HCG sites, 8.1 million GCH sites and 31,925 intrachromosomal contacts spanning more than 1 kb per nucleus (**Fig. 1b-d**). These values were broadly comparable to published single-cell methylation and accessibility assays, while long-range contact recovery fell between Droplet Hi-C^18^ and snm3C-seq^19^ in the datasets examined (**Supplementary Table 3, Supplementary Fig. 1e-h**). The incomplete bisulfite conversion rate was approximately 1.20%, comparable to previously reported single-cell methylation sequencing assays (**Supplementary Fig. 1c-d**). Although differences in sequencing depth, library chemistry and cell types preclude direct comparisons of assay efficiency, these results demonstrate that scNOMe-HiC achieves substantial recovery of all three genomic modalities within individual nuclei.

To evaluate measurement accuracy, we aggregated GM12878 nuclei into pseudobulk profiles and compared them with our previously published bulk NOMe-HiC data from the same cell line. DNA methylation and chromatin accessibility showed strong concordance (Pearson’s r = 0.932 and 0.743, respectively), while chromatin contact maps achieved a stratum-adjusted correlation coefficient (SCC) of 0.98 at 1-Mb resolution (**Fig. 1e-g**). Comparisons with independent single-cell reference datasets further supported assay accuracy, including methylation correlations of 0.59-0.61, accessibility correlation with snATAC-seq of 0.524 and contact-map SCC values of 0.90-0.95 (**Supplementary Fig. 2**). scNOMe-HiC also reproduced established regulatory features, including increased accessibility and reduced methylation at CpG-island-associated promoters, together with localized CTCF footprints and phased patterns (**Supplementary Fig. 3**).

We next evaluated single-nucleus specificity and sequencing saturation. Individual cytosine measurements were predominantly binary, consistent with sparse single-nucleus coverage (**Supplementary Fig. 4a,b**). In a human-mouse mixing experiment, nine of 96 libraries contained substantial contributions from both species, corresponding to a detectable cross-species multiplet frequency of 9.4% (**Supplementary Fig. 4c**), consistent with the occurrence of barcode collisions or multiplets reported in previous single-cell DNA methylation and chromatin conformation assays.^18,20,21^ Downsampling indicated that feature recovery approached approximately 60-70% of fitted saturation levels at the sequencing depths examined. Doubling sequencing depth was predicted to yield only 19-25% additional features (**Supplementary Fig. 5**), supporting a practical balance between sequencing depth and multimodal recovery.

### scNOMe-HiC resolves cell identity in mixtures of human cell lines

To assess whether individual modalities could resolve cellular identity, we profiled a mixture of GM12878 lymphoblastoid cells and IMR-90 fibroblasts, retaining 441 nuclei after quality control (**Supplementary Table 4**). Unsupervised embeddings derived independently from DNA methylation, chromatin accessibility and 3D genome contacts each separated the cells into two populations. Joint integration of the three modalities also produced clearly distinguished clusters (**Fig. 2a**).

**Figure 2.**
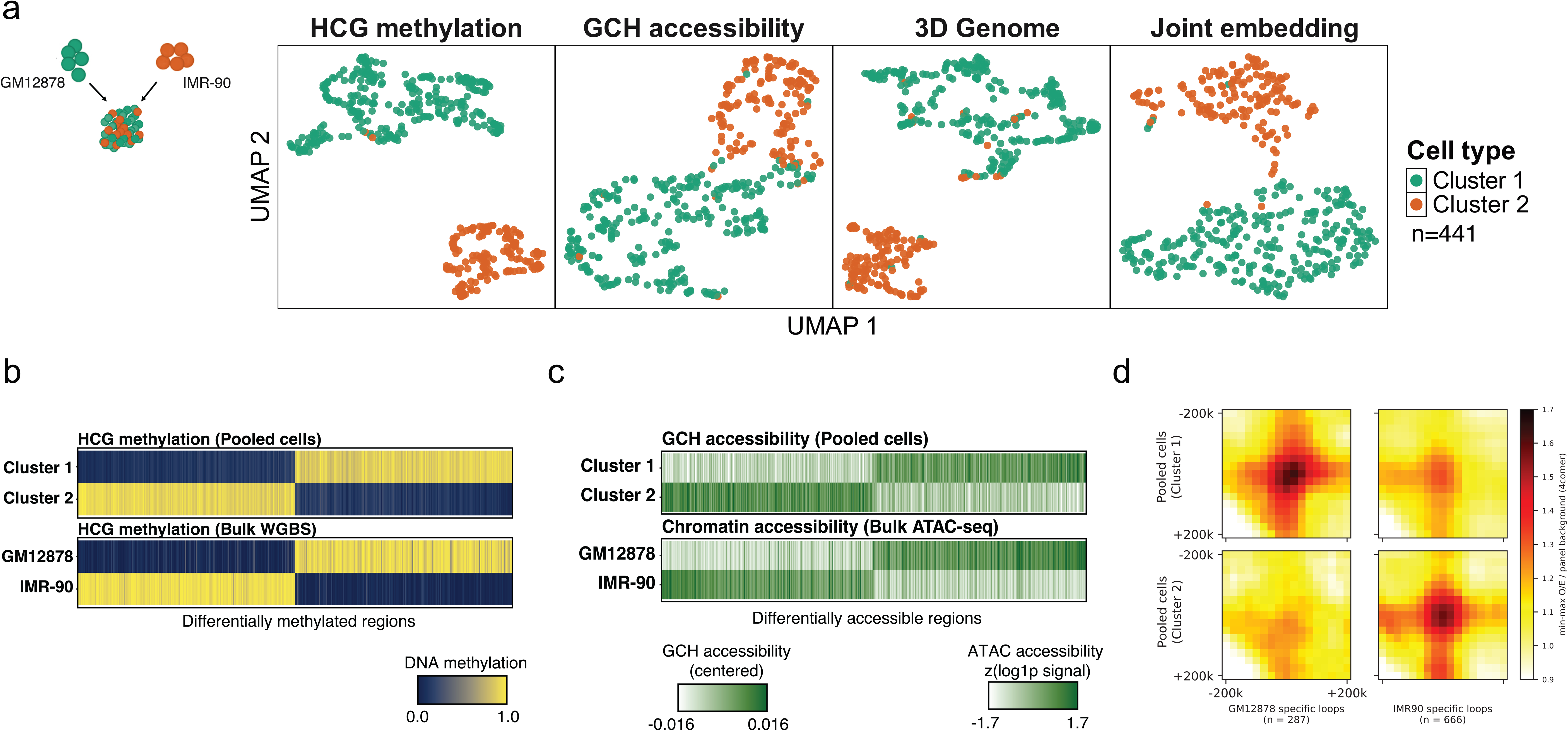
scNOMe-HiC distinguishes cell lines and recapitulates cell-type-specific epigenomic and chromatin interaction profiles. **a,** Schematic of the mixed-cell experiment using GM12878 and IMR-90 cells, and uniform manifold approximation and projection (UMAP) embeddings generated separately from HCG methylation, GCH accessibility and 3D genome contacts, or from their joint integration. Cells are colored by the two identified clusters using HCG methylation (cluster 1, green; cluster 2, orange; n = 441 cells). All four representations distinguish the two cell lines. **b,** DNA methylation profiles across differentially methylated regions distinguishing GM12878 and IMR-90 cells. Heatmaps compare HCG methylation from pooled scNOMe-HiC cells assigned to clusters 1 and 2 (top) with corresponding bulk WGBS profiles from GM12878 and IMR-90 cells (bottom). Methylation levels range from 0 (unmethylated, blue) to 1 (fully methylated, yellow). **c,** Chromatin accessibility profiles across differentially accessible bins (250kb bins) distinguishing the two cell lines. Heatmaps compare pooled scNOMe-HiC z-scored GCH accessibility profiles (top) with bulk ATAC-seq profiles (bottom). **d,** Aggregate Peak Analysis (APA) centered on GM12878-specific (n = 287) and IMR-90-specific (n = 666) chromatin loops, calculated separately for scNOMe-HiC clusters 1 and 2. Contact enrichment is displayed within ±200 kb of the loop anchors, with normalized observed/expected contact intensity indicated by the color scale. Cluster 1 shows greater enrichment at GM12878-specific loops, whereas cluster 2 shows greater enrichment at IMR-90-specific loops, demonstrating recovery of cell-type-specific chromatin interactions.

We assigned cluster identities using independent bulk reference datasets. Differentially methylated regions identified from GM12878 and IMR-90 whole-genome bisulfite sequencing data showed corresponding methylation differences between the scNOMe-HiC clusters (**Fig. 2b**). Similarly, differentially accessible regions identified from bulk ATAC-seq exhibited concordant accessibility patterns in the corresponding single-nucleus populations (**Fig. 2c**).

We further evaluated cell-line-specific chromatin organization using loops identified from reference *in situ* Hi-C datasets. Aggregate contact maps demonstrated preferential enrichment of GM12878-specific loops in the GM12878 cluster and IMR-90-specific loops in the IMR-90 cluster (**Fig. 2d**). Thus, each scNOMe-HiC modality independently captured cell identity, with 1D and 3D epigenetic features consistent with orthogonal reference measurements.

### scNOMe-HiC identifies diverse cell populations in flash-frozen mouse cortex

We next applied scNOMe-HiC to flash-frozen mouse cerebral cortex to evaluate its performance in complex tissues. After quality control, 1,577 nuclei were retained (**Supplementary Table 5**). DNA methylation and accessibility embeddings distinguished major neuronal and non-neuronal populations, whereas contact-based embeddings provided less distinct separation among closely related neuronal subtypes. Joint integration resolved ten cortical populations, including four excitatory neuronal populations, inhibitory neurons, oligodendrocytes, oligodendrocyte precursor cells, astrocytes, microglia and pericyte/endothelial cells (**Fig. 3a**).

**Figure 3.**
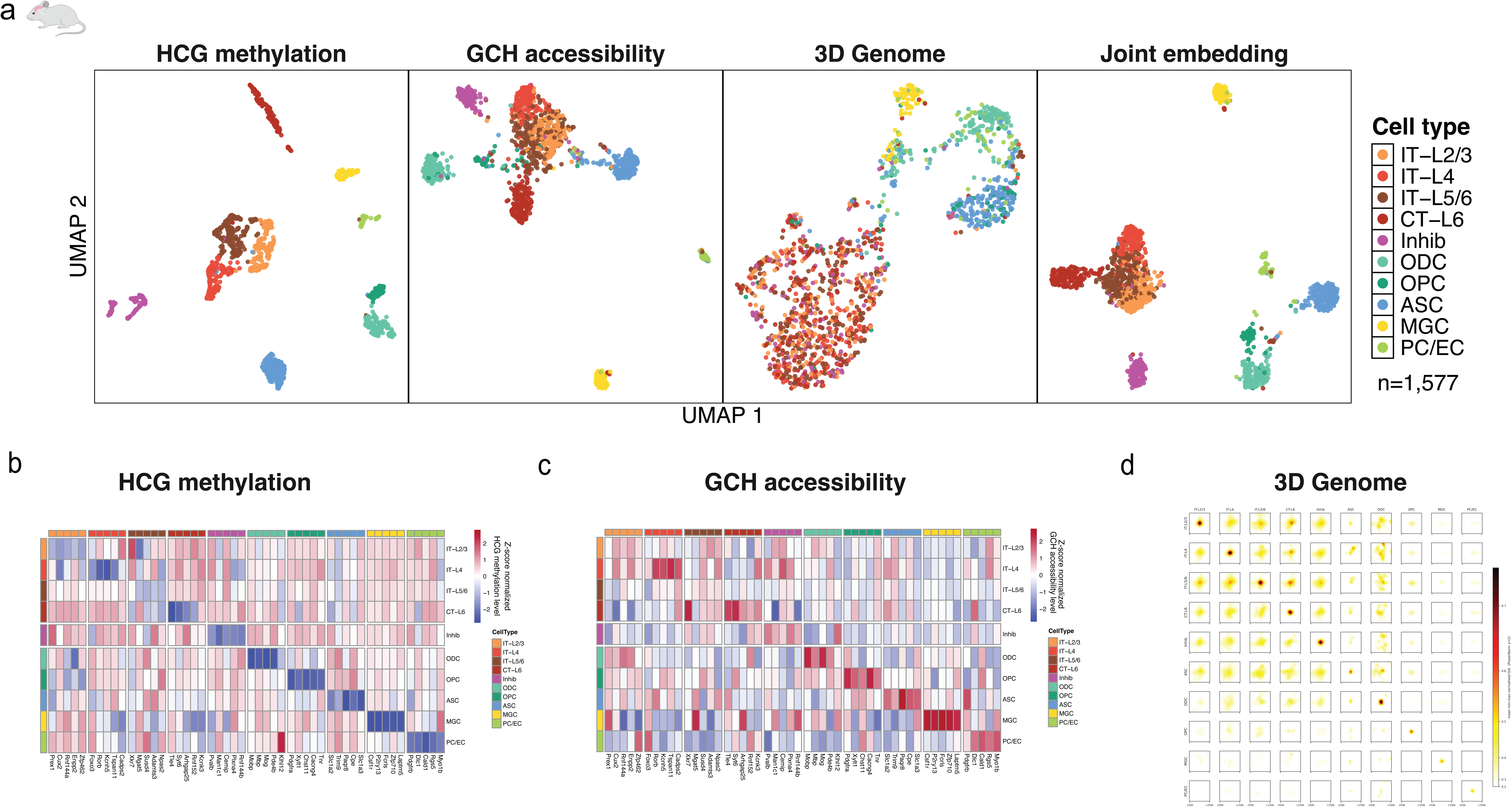
Joint profiling of DNA methylation, chromatin accessibility and 3D genome organization resolves cellular heterogeneity in flash-frozen mouse cortex. **a,** UMAP embeddings of 1,577 nuclei isolated from flash-frozen mouse cortex, generated independently from HCG methylation, GCH accessibility and 3D genome contacts, and by integrating all three modalities. Cells are colored according to ten annotated cortical cell types: intratelencephalic neurons from layers 2/3 (IT-L2/3), layer 4 (IT-L4) and layers 5/6 (IT-L5/6); layer 6 corticothalamic neurons (CT-L6); inhibitory neurons (Inhib); oligodendrocytes (ODC); oligodendrocyte precursor cells (OPC); astrocytes (ASC); microglia (MGC); and pericytes/endothelial cells (PC/EC). **b,** Cell-type-associated DNA methylation patterns at representative marker genes. Heatmap shows z-score-normalized HCG methylation levels across the ten cortical cell types, with marker genes arranged according to their associated cell populations. Rows represent cell types and columns represent genomic loci associated with the indicated genes. **c,** Cell-type-associated chromatin accessibility patterns at the same set of methylation marker genes. Heatmap shows z-score-normalized GCH accessibility across the same ten cortical populations. **d,** Aggregate chromatin contact maps organized by the ten cortical cell types, illustrating cell-type-associated differences in 3D genome architecture. Each tile displays the normalized observed/expected contact signal within ±250 kb of the interaction center. Rows and columns indicate the cortical cell-type comparisons.

To characterize these populations, we examined epigenetic states near established cell-type marker genes. DNA methylation and chromatin accessibility exhibited distinct population-associated patterns consistent with neuronal and glial identities (**Fig. 3b,c**). Because neurons exhibit elevated endogenous non-CpG methylation, particularly at CpA dinucleotides, this methylation could confound M.CviPI-based chromatin accessibility measurements at GCA sites and potentially bias cortical cell-type clustering. To address this concern, we repeated the accessibility analysis using only GCY sites (Y = C or T), excluding GCA sites susceptible to endogenous CpA methylation. GCY-based embeddings recapitulated the major cortical populations, while accessibility profiles at cell-type marker genes retained the expected population-specific patterns (**Supplementary Fig. 6**). These results support the robustness of cortical cell-type identification to potential confounding by endogenous CpA methylation. Aggregated chromatin contact maps further revealed cell-type-associated differences in interaction strengths, demonstrating recovery of 3D epigenetic variation alongside local epigenetic states (**Fig. 3d**).

We further assessed reproducibility across two biological replicates. DNA methylation and accessibility profiles showed high inter-replicate concordance at 250-kb resolution (Pearson’s r = 0.92 and 0.83, respectively), while contact maps were reproducible across multiple genomic resolutions (**Supplementary Fig. 7**). Following Harmony batch correction, nuclei from different experimental batches were well intermixed in the joint embedding, without pronounced stratification by sequencing depth, mapping quality, bisulfite conversion rate or intrachromosomal read fraction (**Supplementary Fig. 8**). These results demonstrate reproducible recovery of all three modalities in frozen tissue and support multimodal characterization of heterogeneous cell populations.

### Joint multimodal profiling resolves copy-number-defined populations in primary human meningiomas

To investigate clinical applicability, we profiled primary meningiomas from two patients across four experimental batches, analyzing 292 nuclei (**Supplementary Table 6**). Genome-wide copy-number analysis identified prominent losses of chromosome arms 22q and 1p, consistent with recurrent meningioma alterations.^22,23^ These patterns distinguished three copy-number alteration (CNA) groups, including two predominantly patient-associated CNA-altered populations and a CNA-low population containing nuclei from both patients (**Fig. 4a**).

**Figure 4.**
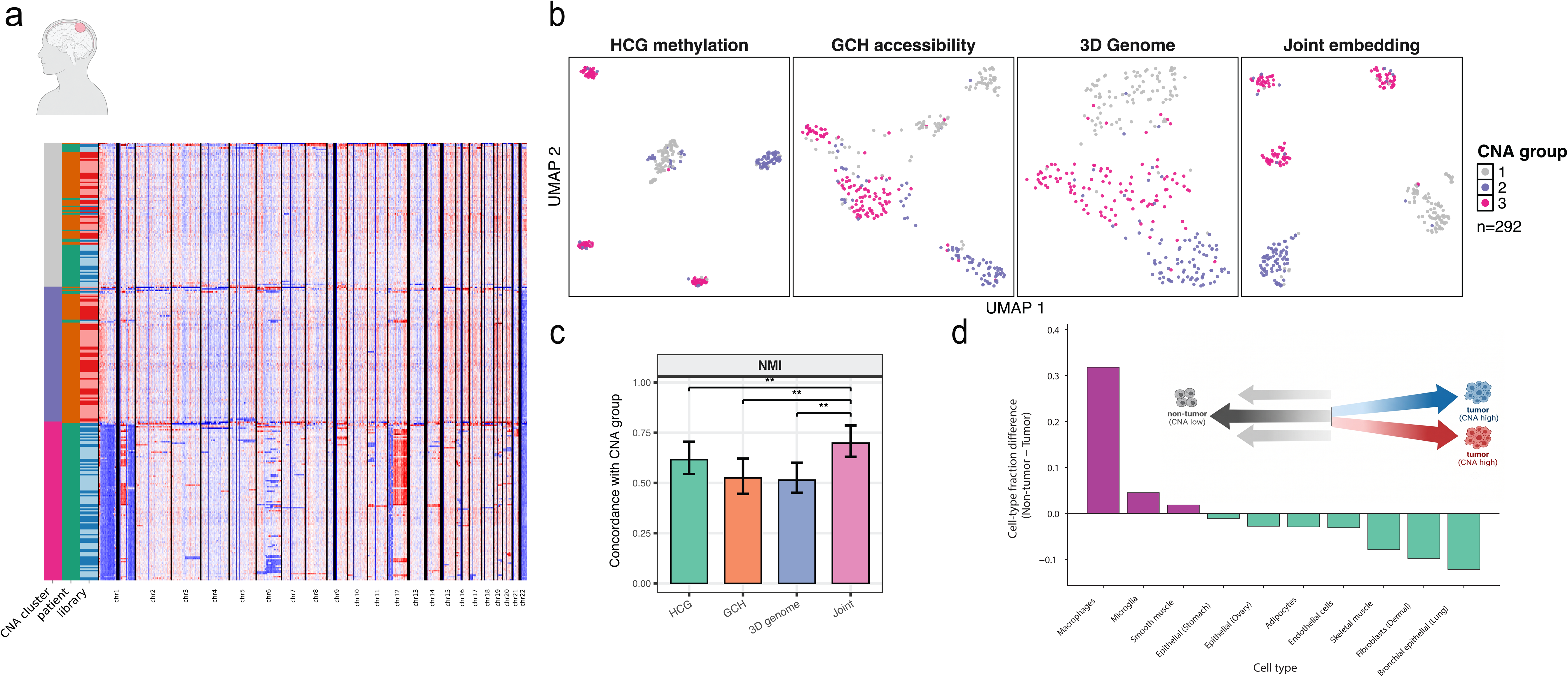
Joint scNOMe-HiC analysis resolves copy-number-defined cellular populations in primary human meningiomas. **a,** Genome-wide copy-number alteration (CNA) profiles inferred from single nuclei of primary human meningiomas. Heatmap shows copy-number variation across chromosomes 1-22, with nuclei organized by CNA-defined clusters and annotated by patient and library. Red and blue signals indicate relative copy-number gains and losses, respectively. **b,** UMAP embeddings of 292 meningioma nuclei based on HCG methylation, GCH accessibility, 3D genome contacts and their joint integration. Cells are colored according to three CNA-defined groups (groups 1-3). Joint embedding provides clearer separation of CNA-defined cell populations than individual modalities. **c,** Quantitative comparison of concordance between modality-based cell clustering and CNA-defined groups, measured using normalized mutual information (NMI). The joint embedding achieves higher concordance with CNA-defined groups than embeddings based on DNA methylation, chromatin accessibility or 3D genome contacts alone. Bars indicate NMI estimates; error bars and significance brackets show the uncertainty and statistical comparisons presented in the figure. Significance is a one-sided paired test (alternative: Joint > X): Wilcoxon signed-rank for kNN purity, paired bootstrap for ARI/NMI, Holm-corrected across the three comparisons within each metric. **d,** Differences in inferred cell-type fractions between CNA-low (non-tumor) and CNA-high (tumor) cell populations. Values are calculated as non-tumor minus tumor fractions for the indicated reference cell types. Positive values indicate greater representation in the CNA-low population, whereas negative values indicate greater representation in the CNA-high population. The accompanying schematic illustrates the separation of CNA-low and CNA-high cellular populations.

We compared the ability of individual modalities and their joint representation to resolve these CNA-defined groups. DNA methylation, accessibility and chromatin contact embeddings each provided partial separation, whereas joint integration yielded clearer segregation (**Fig. 4b**). Clustering based on methylation alone or integrated multimodal features produced broadly consistent population assignments (**Supplementary Fig. 9a,b**). Quantitatively, joint integration achieved normalized mutual information of approximately 0.70 compared with 0.51-0.62 for individual modalities (**Fig. 4c**). Similar improvements were observed for adjusted Rand index (0.731 versus 0.51-0.66) and nearest-neighbor purity (0.87 versus 0.78-0.85, **Supplementary Fig. 9c**).

To investigate the identity of the CNA-low population, we compared aggregated methylation profiles with a reference atlas spanning diverse human cell types. Reference-based deconvolution identified greater enrichment of blood- and immune-associated methylation signatures in CNA-low nuclei than in CNA-altered populations, together with differences in stromal and tissue-associated signatures (**Fig. 4d**). Although these signatures do not definitively establish cellular identity, they support a nonmalignant contribution to the CNA-low population. Together, these results demonstrate that integrating epigenetic and chromatin contact measurements improves resolution of CNA-defined heterogeneity in primary tumors.

### Long-range chromatin contacts link concordant epigenetic states within individual cortical nuclei

We next investigated whether physically contacting genomic loci exhibit greater epigenetic concordance than noncontacting loci with comparable genomic contexts and linear distance. We developed a statistical framework that compares epigenetic states at linked contact ends with nonlinked pairs matched for genomic distance and partner location within the same nucleus (**Supplementary Fig. 10a-c**). Methylation and accessibility at each end were represented by posterior probabilities from two-component beta-binomial models and centered by the corresponding nucleus’s mean epigenetic level.

Among 22,289,970 cortical contact pairs spanning more than 1 kb, 92.1% contained informative GCH sites at both ends, compared with 19.5% for HCG sites and 18.8% informative for both modalities at both ends (**Supplementary Fig. 11**). Thus, paired accessibility measurements were substantially more abundant than paired methylation measurements.

Across genomic distances extending to 10 Mb, accessibility correlations between physically linked ends remained approximately 0.10-0.12, exceeding correlations between matched nonlinked ends (**Fig. 5a**). Excess concordance, defined as Δr = r(linked) − r(nonlinked), was significant in 39 of 40 distance bins for accessibility and 29 of 40 bins for methylation. Cross-modality correlations showed weaker effects, with significant differences in eight bins. Across 252 genomic regions of 10 Mb, accessibility and methylation excess concordance were positively associated (Pearson’s r = 0.52, Spearman’s ρ = 0.26, circular genomic permutation test^24^ P = 0.004, **Fig. 5b**).

**Figure 5.**
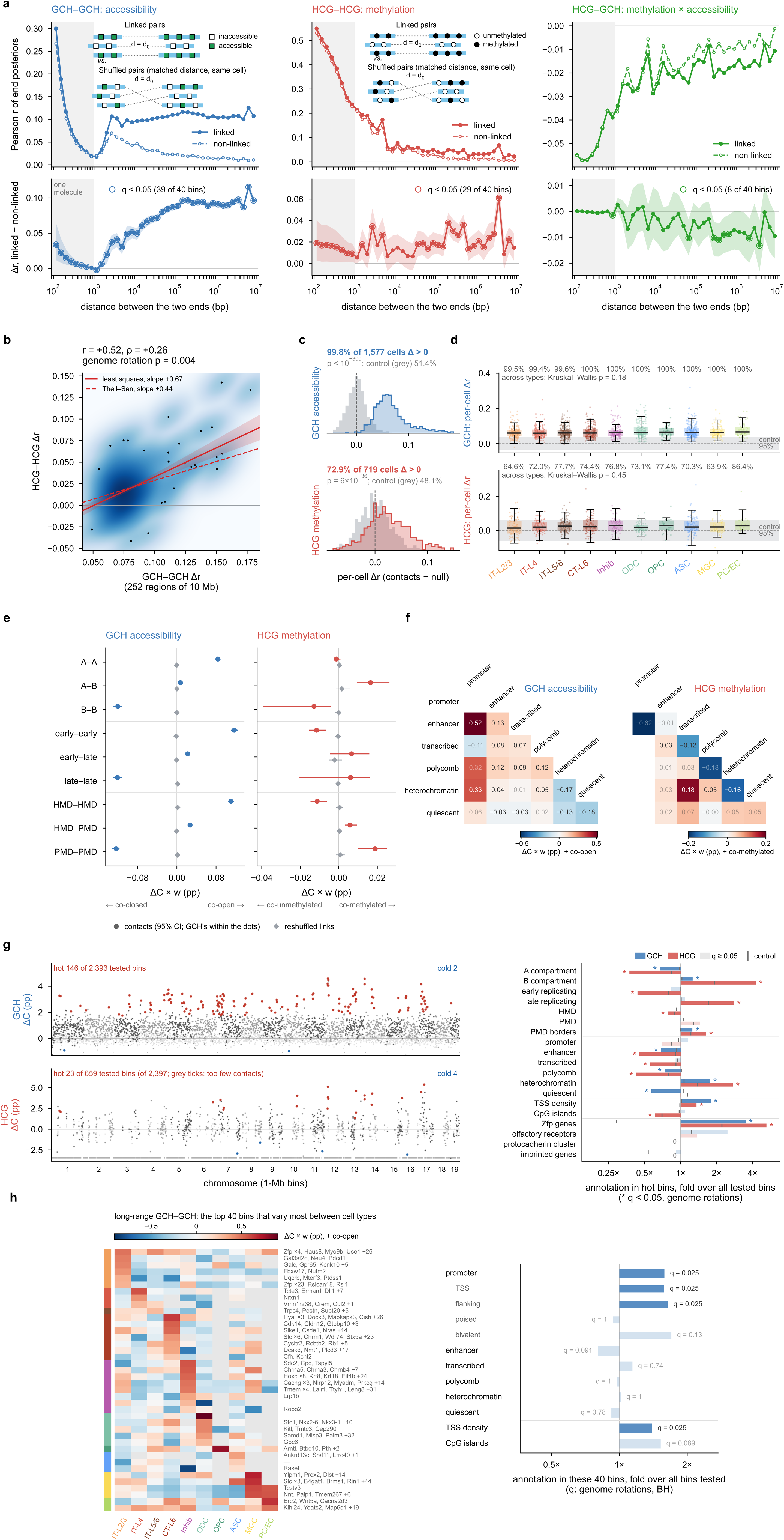
Long-range chromatin contacts exhibit pervasive, chromatin-state-dependent epigenetic concordance in individual cortical nuclei. **a,** Correlation between the two ends’ posteriors by distance for GCH-GCH, HCG-HCG and HCG-GCH pairs (1,577 cells). Top, linked ends of one read pair (solid) and nonlinked controls (dashed), whose partner is another read end from the same cell, 250-kb bin and distance bin but not linked. Grey shading, below 1 kb, where most pairs come from one molecule. Bottom, linked minus nonlinked (Δr). Rings, q < 0.05 (two-sided bootstrap test over cells for each distance bin; Benjamini-Hochberg across all bins and the three measures). Insets, filled squares and circles mark accessible GCH and methylated HCG sites. **b,** HCG-HCG against GCH-GCH Δr in 252 regions of 10 Mb (contacts 1 kb to 10 Mb). Blue shading, point density. Dots, sparsest regions. Lines, least squares (solid, with 95% band) and Theil-Sen (dashed). P, two-sided circular genomic permutation test of Pearson’s r, in which one mark’s regional profile is circularly shifted along the genome against the other. **c,** Per-cell Δr (contacts ≥1 kb) for GCH (1,577 cells) and HCG (719 cells). Grey, control from nonlinked shuffled pairs. P, one-sided exact binomial sign test of whether more than half of cells have Δr > 0. **d,** Per-cell Δr by cell type, with the percentage of cells above zero. Grey bands, 95% range of the control. P, Kruskal-Wallis test across the ten types. **e,** Directional excess concordance (ΔC × w) of linked over reshuffled ends, for contacts classed by A/B compartment, replication timing or common PMD/HMD at each end. Positive, co-open (GCH) or co-methylated (HCG). Negative, co-closed or co-unmethylated. Grey diamonds, reshuffled links. **f,** ΔC × w between chromHMM state groups. Faded values, 95% confidence interval spanning zero. Blank, too few contacts. **g**, Left, ΔC in 1-Mb bins (2,393 tested for GCH, 659 for HCG). Red and blue, hot and cold bins: one-sided z-tests of each bin against the median bin (upper tail for hot, lower tail for cold), with the null distribution fitted to the control map, at 5% FDR (Benjamini-Hochberg). Dark and mid grey alternate by chromosome. Palest grey, control. Grey ticks, untested HCG bins. Right, fold coverage of each annotation in hot bins over all tested bins, for GCH (blue) and HCG (red). Pale bars, q ≥ 0.05. Ticks, control. 0, no hot bin overlaps the annotation. Asterisks, q < 0.05 (two-sided circular genomic permutation test, in which the hot-bin labels are circularly shifted along the genome; Benjamini-Hochberg FDR correction across all tested annotations). **h,** Left, GCH-GCH ΔC × w (as in e, by A/B compartment) for each cell type in the 40 1-Mb bins that differ most between the ten types (largest between-type standard deviation), out of 276 of 2,362 tested bins that differ at 5% FDR (Cochran’s Q test of heterogeneity, with the null distribution fitted to the control; Benjamini-Hochberg). Red, co-open; blue, co-closed; grey, too few contacts. Color strip, the cell type in which each bin is most co-open. Gene names, protein-coding genes in each bin (GENCODE vM25; gene families collapsed). Right, fold coverage of each annotation in these 40 bins over all tested bins, for chromHMM states (promoter in total and by type: TSS, flanking, poised and bivalent, the last counted here as promoter rather than polycomb as in f), TSS density and CpG islands. Pale bars, q ≥ 0.05. q, two-sided circular genomic permutation test as in g (Benjamini-Hochberg FDR correction across all tested annotations). Error bars and bands, 95% confidence intervals from resampling cells.

Excess concordance was also evident within individual nuclei. Accessibility Δr was positive in 1,574 of 1,577 nuclei (99.8%, median Δr = 0.061, one-sided sign test P < 10⁻^3^⁰⁰), compared with 51.4% of negative-control comparisons (**Fig. 5c**). Methylation Δr was positive in 72.9% of 719 evaluable nuclei (median Δr = 0.022, P = 6 × 10⁻^3^⁶), compared with 48.1% of controls. Concordance was similarly prevalent across ten cortical populations, without significant differences in its magnitude between cell types (Kruskal-Wallis P = 0.18 for accessibility and 0.45 for methylation, **Fig. 5d**). These findings establish pervasive contact-associated epigenetic concordance at single-cell resolution.

To evaluate whether endogenous CpA methylation contributed to the accessibility concordance signal, we repeated these analyses using GCY sites, excluding GCA sites that may be affected by endogenous CpA methylation. GCY-derived accessibility reproduced the distance-dependent excess concordance (38 of 40 bins, q < 0.05), its regional association with DNA methylation concordance (Pearson’s r = 0.49, circular genomic permutation test P = 0.004), and widespread positive excess concordance across individual cortical nuclei (98.9% of 1,577 nuclei), supporting the robustness of these findings to exclusion of GCA sites (**Supplementary Fig. 12**).

Because M.CviPI labeling occurs after proximity ligation, we examined whether shared M.CviPI enzyme footprinting of the ligated DNA molecule could artificially increase concordance between contact ends. We analyzed 10.8 million contacts spanning at least 10 kb from 1,577 cortical nuclei, stratified by the DNA separation between informative sites across the ligation junction (**Supplementary Fig. 13**). Along unligated molecules, accessibility correlation declined approximately tenfold from 50 to 1,000 bp (Pearson’s r = 0.36 to 0.037), whereas contact-linked concordance remained elevated across junction distances, with excess correlation (Δr) of 0.062-0.090 at separations of 100-1,000 bp and 0.106 beyond 1 kb. A pronounced junction-proximal increase in accessibility concordance was restricted to the 0.4% of contacts with informative sites within 100 bp of the junction and was not observed for endogenous HCG methylation. Contact-associated methylation concordance persisted across junction distances (Δr = 0.01-0.04), and trans contacts showed a similar accessibility pattern to cis contacts. Together, these results distinguish a localized junction-proximal labeling effect from the widespread contact-associated accessibility concordance observed at larger separations.

To assess whether contact-associated epigenetic concordance extends beyond mouse cortex, we applied the same analytical framework to human GM12878 and IMR-90 cell lines and primary meningiomas (**Supplementary Fig. 14**). Accessibility concordance remained widespread, with significant excess concordance in 37 of 40 genomic-distance bins in the combined cell-line dataset and 38 of 40 bins in meningiomas (q < 0.05). Positive per-nucleus accessibility concordance was observed in 99.7% of nuclei in both datasets. DNA methylation concordance was also prevalent, although fewer nuclei had sufficient informative measurements, and regional accessibility and methylation concordance were positively associated (Pearson’s r = 0.68 and 0.69, respectively). Concordance magnitude varied among meningioma cell populations (Kruskal–Wallis P < 0.001 for both modalities), indicating that pervasive contact-associated concordance is preserved across biological systems while its strength varies with cellular context.

We next examined how concordance depended on the chromatin environment. Using a signed statistic distinguishing preferentially co-open from co-closed accessibility states, we observed co-open biases for contacts within A compartments, early-replicating regions and highly methylated domains, whereas B compartments, late-replicating regions and partially methylated domains favored co-closed states (**Fig. 5e**). At finer functional resolution, enhancer-promoter and enhancer-enhancer contacts showed co-open accessibility biases (+0.52 and +0.13 percentage points), while heterochromatin-heterochromatin and quiescent-quiescent contacts favored co-closed states (−0.17 and −0.18 percentage points). Enhancer-promoter contacts also exhibited preferentially co-unmethylated methylation states (−0.62 percentage points, **Fig. 5f**). These patterns indicate that contact-associated concordance reflects distinct epigenetic states across active and repressed chromatin environments.

At 1-Mb resolution, we identified 146 bins with elevated concordance and two with reduced concordance at 5% false discovery rate (**Fig. 5g**). Accessibility hotspots were enriched for B compartments, heterochromatin, partially methylated domain boundaries, zinc-finger genes and transcription start site density. Methylation analysis identified 23 elevated and four reduced bins among 659 evaluable regions, with overlapping enrichment patterns.

Although global concordance was similar across cortical cell types, its genomic distribution differed. We identified 276 of 2,362 bins exhibiting significant between-cell-type heterogeneity in signed accessibility concordance (**Fig. 5h**). The 40 most variable bins were enriched for promoter-associated annotations and transcription start site density (q = 0.025), contrasting with the heterochromatin-associated enrichment of overall concordance hotspots.

Finally, three alternative nonlinked-control strategies consistently recovered positive accessibility concordance in 99.7-100% of nuclei and methylation concordance in 72.9-75.5% (**Supplementary Fig. 15**). Regional associations between modalities also remained significant. Alternative analyses preserved broad chromatin-state-dependent directional patterns, although effect sizes for individual regulatory combinations varied substantially (**Supplementary Fig. 16**). Thus, pervasive excess concordance is robust to control selection, while specific chromatin-state effect estimates require more cautious interpretation.

### Allele-resolved scNOMe-HiC reconstructs X-chromosome inactivation at single-cell resolution

X-chromosome inactivation provides a natural model for investigating the relationship between local epigenetic states and large-scale chromatin organization. The active X chromosome (Xa) and inactive X chromosome (Xi) coexist within the same nucleus but exhibit distinct 1D and 3D epigenetic features, including differential DNA methylation and extensive reorganization of chromatin interactions.^25,26^ We therefore performed allele-resolved scNOMe-HiC analyses to determine how DNA methylation, chromatin accessibility and 3D genome folding differ between chromosome copies and whether these relationships are maintained during X inactivation.

We assigned chromatin contacts and their associated epigenetic measurements to individual X-chromosome haplotypes using phased heterozygous single-nucleotide polymorphisms (SNPs, **Fig. 6a**). Xi was identified using increased methylation at X-linked CpG islands outside pseudoautosomal and escape regions. In GM12878 cells, 15,854 and 15,738 contacts were assigned to the two haplotypes across 469 nuclei, with approximately 92% of nuclei identifying the same haplotype as Xi.

**Figure 6.**
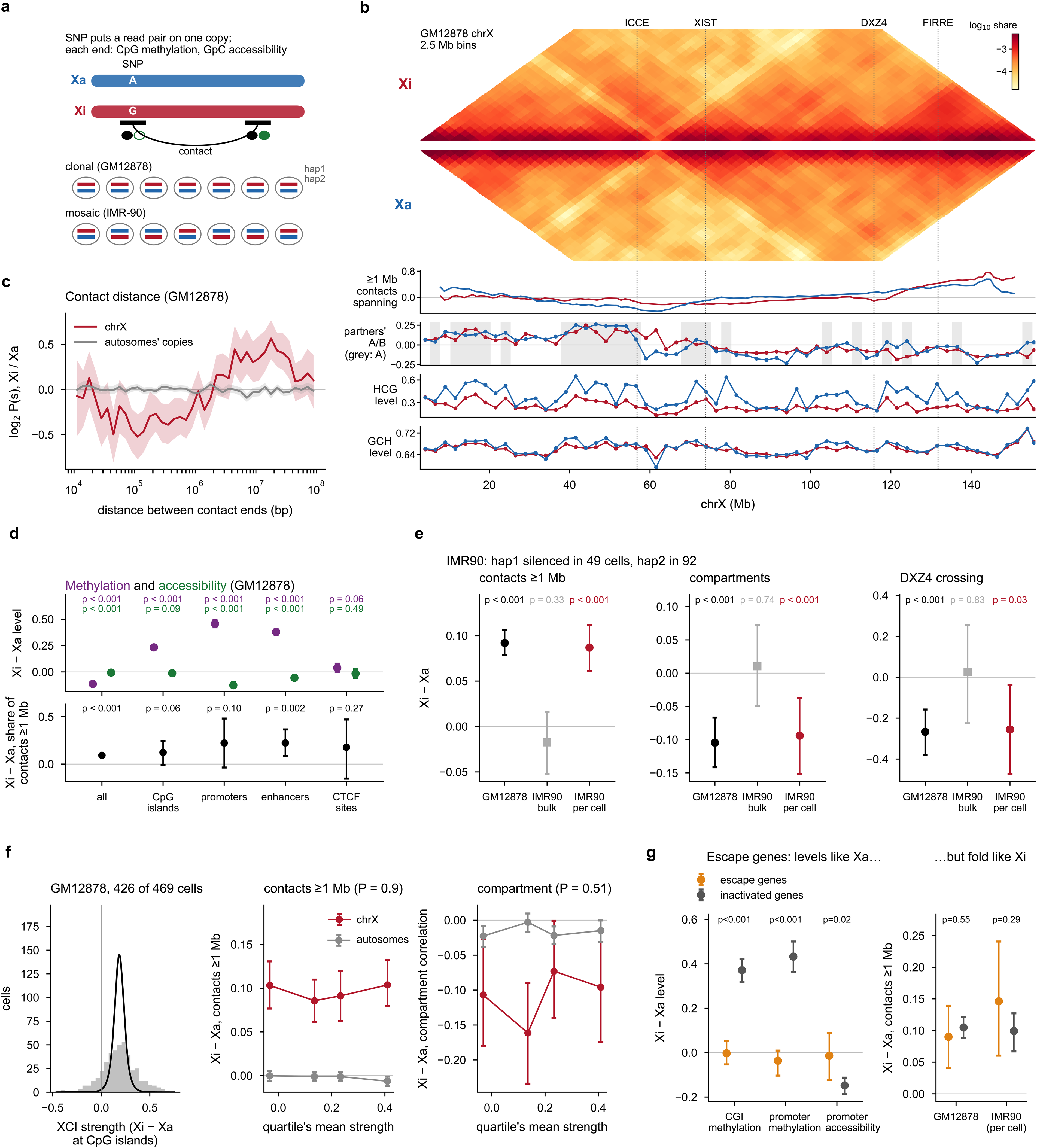
Allele-resolved scNOMe-HiC resolves mosaic X inactivation and distinct local epigenetic and chromosome-scale folding states. **a,** Allele assignment strategy. In each cell, the inactive X (Xi) is the copy that is more methylated at X-linked CpG islands, excluding PAR1 and escape genes. **b,** Xi (red) and active X (Xa, blue) of GM12878 in 2.5-Mb bins. Top, contact maps colored by log₁₀ share of each copy’s contacts. Tracks, contacts ≥1 Mb spanning each position (log₂ observed/expected), bulk A/B score of contact partners (grey, A bins), and HCG and GCH levels. **c,** Log₂ ratio of Xi to Xa contact probability by distance (GM12878, 469 cells). Grey, autosomal copies. **d,** Xi minus Xa at X-linked elements in GM12878, excluding PAR1 and escape genes. Top, methylation (purple) and accessibility (green). Bottom, share of contacts ≥1 Mb among contacts ≥20 kb with an end at each element. P, two-sided z-test of Xi minus Xa against zero, using the standard error from resampling cells. **e,** X-inactivation-associated chromatin organization differences at long-range interaction frequency, compartment organization and DXZ crossing. Xi minus Xa in GM12878 (black) and IMR-90, with IMR-90 haplotypes compared as in bulk data (grey) or oriented by each cell’s Xi (red). P, two-sided z-test of each difference against zero, using the standard error from resampling cells. **f,** Relationship between cell-specific X-inactivation strength and chromosome-scale folding in GM12878 (426 evaluable nuclei). X-inactivation strength is defined as the Xi minus Xa methylation difference at X-linked CpG islands. Left, observed distribution of X-inactivation strengths (histogram) compared with the distribution expected from site-sampling variation alone (black line). Middle and right, Xi minus Xa differences in the proportion of contacts spanning at least 1 Mb and in compartment-score correlation, respectively, across quartiles of X-inactivation strength. Red, chromosome X. Grey, autosomes. P values were calculated using two-sided permutation tests of the regression slope across quartiles, with 200 permutations of X-inactivation strength among nuclei. **g,** Allele-specific epigenetic and structural differences between escape genes (orange, 53 regions) and genes subject to X inactivation (dark grey, 531 regions). Left, Xi minus Xa differences in CpG island methylation, promoter methylation and promoter accessibility. Right, Xi minus Xa differences in the proportion of contacts spanning at least 1 Mb in GM12878 and IMR-90, with X-inactivation status assigned separately in each IMR-90 nucleus. P values compare escape genes with inactivated genes using two-sided z-tests, with standard errors estimated by bootstrap resampling of phased SNPs for epigenetic measurements (left) or cells for contact measurements (right). Shaded bands and error bars indicate 95% confidence intervals estimated by bootstrap resampling of cells (c-f and g, right) or phased SNPs (g, left).

Allele-resolved contact maps recovered previously established Xi-specific architecture, including bipartite megadomains separated by DXZ4, increased long-range interactions and reduced conventional compartment segregation (**Fig. 6b**).^26–28^ Among contacts spanning at least 20 kb, 64.5% of Xi contacts extended beyond 1 Mb compared with 55.3% of Xa contacts, a difference of 9.2 percentage points (95% CI, 7.9-10.6, **Fig. 6c**). Compartment-score correlation between contact ends was lower on Xi than Xa (0.17 versus 0.27).

Xi also exhibited characteristic epigenetic differences. Consistent with previous studies showing increased gene-body methylation on Xa but increased promoter CpG island methylation on Xi,^25,29^ overall DNA methylation was lower on Xi, whereas CpG islands, promoters and enhancers exhibited increased methylation relative to Xa, with differences of approximately 23, 46 and 38 percentage points, respectively (**Fig. 6d**). Promoters and enhancers were also less accessible on Xi, consistent with the reduced accessibility of regulatory elements associated with X inactivation,^26^ whereas average accessibility across the chromosome and accessibility at CTCF-binding sites differed relatively little between copies.

We next investigated whether single-cell allele resolution could recover established X-inactivation-associated chromatin organization differences that might be obscured by cellular mosaicism. Random X inactivation generates populations of female cells in which either the maternal or paternal X chromosome is inactive, and the resulting mosaicism has been documented in previous studies.^30^ Unlike GM12878 cells, IMR-90 cells exhibited inactivation of either X-chromosome haplotype, with haplotype 1 identified as Xi in 49 nuclei and haplotype 2 in 92 nuclei (**Fig. 6e**). Pooling contacts by haplotype obscured differences in long-range interaction frequency, compartment organization and DXZ4 crossing (P = 0.33, 0.74 and 0.83, respectively). In contrast, orienting haplotypes by each nucleus’s Xi status recovered all three structural signatures (P < 0.001, P < 0.001 and P = 0.03, respectively, **Fig. 6e**). These results demonstrate the importance of cell-specific allele assignment when X inactivation is mosaic.

To examine whether local epigenetic differences were associated with chromosome-scale folding, we stratified 426 GM12878 nuclei by Xi–Xa CpG-island methylation differences. Despite substantial cell-to-cell variation, methylation differences showed no detectable association with Xi-specific long-range contact enrichment (P = 0.90) or compartment segregation (P = 0.51, **Fig. 6f**).

We further compared 53 escape-gene regions with 531 genes subject to X inactivation. Escape genes retained Xa-like methylation and accessibility, whereas inactivated genes exhibited increased promoter methylation and reduced accessibility on Xi (**Fig. 6g**). Nevertheless, escape-gene regions showed Xi-associated long-range contact enrichment comparable to inactivated genes (+0.090 versus +0.105 in GM12878, P = 0.55). No significant difference was also detected in IMR-90 cells (P = 0.29). These findings suggest that local epigenetic states and chromosome-scale folding can exhibit distinct patterns during X inactivation.

Finally, elevated X-chromosome methylation concordance in haplotype-pooled analyses was largely explained by baseline Xi–Xa methylation differences (**Supplementary Fig. 17a**). Allele-aware analyses nevertheless detected accessibility concordance on both Xi and Xa, without a significant difference between the copies across evaluated distances (**Supplementary Fig. 17b**). Although limited allele-specific contact coverage precludes excluding smaller differences, these findings suggest that long-range accessibility concordance can persist despite extensive chromosome-scale reorganization during X inactivation.

## Discussions

In this study, we developed scNOMe-HiC, a single-cell multiomic technology that simultaneously profiles endogenous DNA methylation, chromatin accessibility and 3D genome contacts, enabling both epigenetic marks to be measured at the ends of individual chromatin-contact molecules. Extending our previous bulk NOMe-HiC approach to individual nuclei, scNOMe-HiC preserves molecular linkage between interacting genomic regions and their epigenetic states while resolving cellular heterogeneity. Benchmarking demonstrated substantial recovery of all three modalities, strong agreement with independent reference datasets and reproducibility across biological replicates. Application to human cell lines, frozen mouse cortex and primary meningiomas demonstrated its utility across diverse biological contexts. Importantly, joint integration of all three modalities improved the resolution of copy-number-defined meningioma populations compared with individual modalities, highlighting their complementary contributions to cellular characterization.

Beyond cellular characterization, scNOMe-HiC enables quantitative investigation of epigenetic concordance between spatially proximal genomic loci. Previous studies, including Methyl-HiC, bulk NOMe-HiC and CHARM, demonstrated relationships between epigenetic states and chromatin contacts, including coordinated methylation and accessibility between interacting loci. However, linearly proximal genomic regions can exhibit similar epigenetic states independently of their physical interactions, raising the question of how much additional concordance is associated with observed contacts beyond that expected from genomic context and linear distance. By comparing physically linked contact ends with nonlinked ends matched for genomic distance and location within the same nucleus, we quantified excess contact-associated concordance while accounting for regional epigenetic similarity and distance-dependent correlations. We found that contacting loci exhibited excess concordance across genomic distances extending to 10 Mb, with substantially stronger and more consistent effects for chromatin accessibility than DNA methylation. This excess was detected in nearly all cortical nuclei, establishing its pervasive nature at single-cell resolution.

Importantly, contact-associated concordance depended on chromatin environment. Contacts between active regulatory elements, including enhancer-promoter interactions, preferentially exhibited co-open accessibility and co-unmethylated DNA methylation states, whereas contacts within repressed chromatin favored co-closed accessibility. Regions with elevated overall concordance were enriched for heterochromatin-associated annotations and zinc-finger gene clusters, indicating that long-range epigenetic concordance extends beyond canonical regulatory interactions. Although global concordance was similarly prevalent across cortical cell types, its genomic distribution varied significantly, with the most cell-type-variable regions enriched near promoters and transcription start sites. This contrast suggests that regions contributing most strongly to overall concordance differ from those exhibiting the greatest cell-type specificity. Together, these findings reveal that contact-associated concordance reflects chromatin-state-dependent epigenetic organization, with distinct regional patterns across cell populations. However, the estimated magnitude of concordance for individual chromatin-state combinations was sensitive to the matched-control strategy, warranting caution when interpreting specific effect sizes.

Allele-resolved analyses of X-chromosome inactivation further demonstrated the value of simultaneous 1D and 3D epigenetic profiling in the same nuclei. scNOMe-HiC recapitulated established Xi-specific features, including increased long-range interactions, reduced conventional compartmentalization and characteristic DNA methylation differences. In IMR-90 cells, mosaic X inactivation obscured these chromosome-scale chromatin signatures when contacts were pooled by haplotype, whereas cell-specific assignment of Xi and Xa recovered them. Moreover, the magnitude of Xi-associated methylation differences showed no detectable association with chromosome-scale folding differences, despite substantial cell-to-cell variation. At escape genes, Xi retained active-X-like methylation and accessibility while exhibiting long-range contact patterns characteristic of the inactive chromosome. These findings suggest that local epigenetic states and chromosome-scale folding can exhibit distinct patterns of organization during X inactivation, highlighting relationships that may be obscured by population-level averaging.

Several limitations remain. First, informative CpG sites were substantially less abundant than GpC sites at paired contact ends, reducing statistical power for methylation concordance analyses and complicating direct comparisons between modalities. Second, individual-nucleus isolation and relatively deep sequencing increase experimental complexity and cost, while sparse single-cell contacts constrain the resolution of specific regulatory interactions, particularly in allele-resolved analyses. Improvements in assay efficiency, cytosine conversion chemistry and throughput could expand coverage and applicability. Third, although within-nucleus controls matched for genomic distance and location reduce confounding from genomic context and cellular heterogeneity, residual influences from local chromatin state, sequence composition, mappability and other unmeasured genomic features cannot be excluded. Importantly, excess concordance represents an association with observed physical contacts rather than evidence that contacts cause epigenetic coordination. Future perturbation experiments integrating chromatin architecture, epigenetic regulation and transcriptional measurements will be necessary to distinguish whether physical interactions promote concordance or preferentially connect regions with pre-existing similar states.

In summary, scNOMe-HiC establishes a framework for investigating epigenetic coordination across the 3D genome within individual nuclei. By revealing pervasive, chromatin-state-dependent contact-associated concordance and distinct patterns of local and chromosome-scale epigenetic organization during X inactivation, this approach provides insights into the relationship between chromatin architecture, epigenetic states and cellular heterogeneity.

## METHODS

### Cell culture

The IMR-90 human lung fibroblast cell line was purchased from ATCC and maintained in Eagle’s Minimum Essential Medium supplemented with 10% FBS and 100 U/mL Penicillin-Streptomycin Solution (Gibco 15140122). After reaching 70-80% confluence, the cells were detached and harvested with 0.25% Trypsin and harvested by centrifuge at 500g 5 min room temperature. The human B-lymphoblastoid cell line GM12878 was purchased from Coriell and cultured in RPMI-1640 supplemented with 15% FBS, 1x GlutaMAX (Gibco) and 100U/mL Penicillin-Streptomycin (Gibco 15140122). GM12878 cells were harvested at a density of 0.7 to 0.8 M/mL by centrifuge at 500g 5 min. Only early-passage cell lines are used for downstream experiments.

### Crosslink and nuclei isolation from cell line and mouse cortex

For cell line experiments, 2 to 4 millions cells were crosslinked at a density of 1 million cells per mL in PBS with 1% formaldehyde for 10 min at room temperature. For the mixed human cell type experiment, IMR-90 and GM12878 cells were harvested and mixed at 1:1 ratio and crosslinked in the same tube. Crosslink was stopped by adding 2.5M Glycine to a final concentration of 0.2M. Then cells were washed with 1xPBS, and resuspended in the nuclei isolation buffer (10mM Tris-HCl (ph8.0), 10mM NaCl, 0.2% NP-40, 1x cOmplete protease (Roche 11873580001)) and incubated on ice for 1 hour. After that, nuclei were pelleted at 2500 g for 5 min at 4°C, washed with 500 µL ice-cold nuclei isolation buffer, and pelleted again at 2500 g for 5 min at 4°C. The nuclei were then ready for bulk NOMe-HiC treatment.

Two flash frozen mouse cortex (C57BL/6 strain, 8 weeks, male) was purchased from TransnetYX. Before starting the nuclei isolation, pre-cool forceps, razor blade, dounce homogenizer (7mL) and petri dish on dry ice. Twist and disassociate the mouse cortex with pestle in 0.3mL ice-cold PBS, then transfer to a 15mL tube and add an additional 9.7mL of PBS. Frozen mouse cortex was fixed with 1% formaldehyde at room temperature for 10 min. Crosslinking was stopped by adding 2.5M Glycine to 0.2M and incubating at room temperature for 5 min. Wash with 10mL ice-cold NF1 buffer (10 mM Tris-HCl pH 8.0, 1 mM EDTA, 5 mM MgCl2, 0.1 M sucrose and 0.5% Triton X-100, add 1xcOmplete protease inhibitor before use) twice by centrifuge at 1100g for 5 min at 4°C. Resuspend in a 5mL NF1 buffer and incubate on ice for 30 min. Transfer the homogenate to a 7mL glass dounce and pass through the loose pestle to release the nuclei. Next transfer the homogenate through a 70 µm filter to a 50mL tube, add an additional 15mL ice-cold NF1 buffer more to the same tube. Underlay 5mL sucrose cushion (1.17M sucrose, 10 mM Tris-HCl pH 8.0, 3 mM MgCl2 and 1 mM DTT, 1xcOmplete protease inhibitor) below the homogenates. Centrifuge at 3220g for 30 min at 4°C with brakes on “0”. The nuclei should be visible as a white/beige pellet below the sucrose cushion at the bottom of the tube. Remove the supernatant carefully without disturbing the pellet. Wash again with an NF1 buffer and count the nucleus number under a microscope, split the nuclei 2 to 4M per reaction. The nuclei were then ready for NOMe-HiC treatment.

### Nuclei membrane permeabilization, restriction enzyme digestion, proximal ligation and GpC methyltransferase treatment

Crosslinked nuclei were permeabilized with 0.5% SDS at 62°C for 20 min, then quenched with 0.1% Triton X-100 at 37°C for 10min. Chromatin was digested with methylation sensitive restriction enzyme 100 U DpnII at 37 °C with mixing overnight. The next day, DpnII was inactivated at 65°C for 20 min and cooled to room temperature and subjected to blunt-end fill-in. Proximal ligation was performed using T4 DNA ligase (NEB) at room temperature for 4 hours and centrifuged at 500g for 4min at 4°C. To capture the GpC methyltransferase footprint, the nuclei pellet was resuspended in 282 µL 1x GpC buffer, followed by adding 218 µL reaction mixture (150µL 1M Sucrose, 17µL 10x GpC buffer, 1.5µL 32mM SAM and 50 µL 4U/μl M.CviPI ) and incubated at 37 °C for 7.5 min. An additional 25 µL of 4U/µL M.cviPI and 1.5 µL 32mM SAM were added and incubated at 37 °C for 7.5 min for an enhanced treatment.

### Single nucleus sorting, bisulfite conversion and library preparation

After GpC methyltransferase treatment, nuclei were pelletted and resuspended in 1xPBS and stained with 1:250 DRAQ7 (Abcam, ab109202). Then the nuclei were FACS sorted using BD Aria II or ThermoFisher Bigfoot (nozzle size 100 μm). Each single nucleus was sorted into a single well of a 96-well PCR plate containing 2.5 µL protease digestion solution ( Applied Biosystems A31881). For each batch of experiments, 3 multi-cell controls (1000 nuclei, 100 nuclei and 10 nuclei) and 3 blank controls (no nucleus well) were randomly distributed across the PCR plate. Reverse crosslink was conducted at 56 °C 1hr. Then bisulfite conversion was performed using EZ-96 DNA Methylation-Direct™ Kit (Zymo D5023) according to the manufacturer’s manual. Next, random priming was performed to incorporate an indexed R1 stubby adapter to 5’ ends for later multi-well pooling and reduce fragment size to make it compatible with Illumina sequencing. Exonuclease I (Qiagen X8010L) and Shrimp Alkaline Phosphatase (NEB M0371) were used to digest the unused random primers and inactivate unincorporated dNTPs, followed by 0.8x AMPure beads cleanup. Next, xGen Adaptase Module (IDT) was used to incorporate a stubby adapter to 3’ ends. Finally, library amplification was performed using primers with unique dual indexes (IDT). Libraries were quantified with Qubit and size was measured with TapeStation. Qualified libraries were pooled together and sequenced by 150PE in NovaSeq 6000 S2 or HiSeq X Ten platform with 20% phi-X spike in.

### Mapping

Sequenced raw data is processed through sc_NOMeHiC_pipeline(v1.0.0). The main mapping protocol included the following steps. FASTQ files are demultiplexed into single cells using demultiplex_ecker_scWGBS.pl in bisulfiteHiC package with reference index file. After separated to each single cell, reads are trimmed using Trim Galore!(v0.6.7, Cutadapt v5.2)^31^ with parameters “--paired_end --clip_R1 15 --clip_R2 15 --three_prime_clip_R1 5 --three_prime_clip_R2 5” to remove adapters and low-quality reads. Reads are mapped to human reference genome (GRCh38 no-alt analysis set, GCA_000001405.15) using bhmem (bisulfiteHiC v0.38)^10^, a bisulfite- and Hi-C aware aligner built on BWA-MEM. The C>T and G>A converted reference genome is generated with the genome_preparation function in Bismark(v0.24.2)^32^ and indexed with BWA(v0.7.18)^33^. Each mate is aligned to both converted reference genome and better-scored alignment is retained per pair. PBAT conversion frame is applied by -pbat parameter. Two mates are permitted to align to different converted references by -nonDirectional parameter. Read pairs aligned to different chromosomes are retained by parameter -outputMateDiffChr. Each alignment is annotated with an XG tag indicating the converted reference to which it aligned, and an XR tag indicating the conversion applied to the read. For read pairs with chimeric ligation signature, inferred insert size(TLEN) is set to zero so those reads are retained through downstream filtering. Then the alignments are name-sorted, mate-score-annotated, coordinate-sorted, and duplicates marked using samtools sort, fixmate, and markdup(samtools v1.21)^34^. MD and NM tags were then recomputed against the reference with samtools calmd(samtools v1.21).

### Methylation calling

Cytosine methylation is called per single cell with Bis-SNP(BisulfiteGenotyper)^35^ with NOMe-seq mode using parameter “-out_modes NOMESEQ_MODE -sm GM -stand_call_conf 20 -mmq 30 -mbq 5 -mm 0.3 -minPatConv 1.0 -minConv 0”. The resulting VCF files are sorted and processed with VCFpostprocess, which annotates GCH, HCG, GCG, and HCH, masks locus overlapping with called SNP, and apply filter for C+T read depth of 1 with parameter “-C GCH -C HCH -C GCG -C HCG -minCT 1 -qual 1”. Then those quality passed methylation calls are converted to per-base BED files for GCH and HCG, separately.

### 3D genome processing

For each single cell, chromatin contacts are extracted from duplicate-marked alignments by retaining paired, primary, non-duplicate, quality passing reads with mapping quality more than 30 (samtools view -f 1 -F 1804 -q 30, v1.21) and converted to juicer format contact pairs by sam2juicer_new.py (bisulfiteHic v0.38).

### Quality Controls for scNOMe-HiC

For all samples, cells are retained for downstream analysis if they have > 80,000 total fragments, non-CpG(TCT) methylation on chr21(chr 19 for mouse) < 5%, >1,000,000 covered GCH sites, >150,000 covered HCG sites, and >2,000 cis contacts (distance more than 1 kb away).

### Analysis of Methylation data

For HCG methylation, per-cell methylation levels for 250kb bins and genomic bins are calculated based on such calculation:

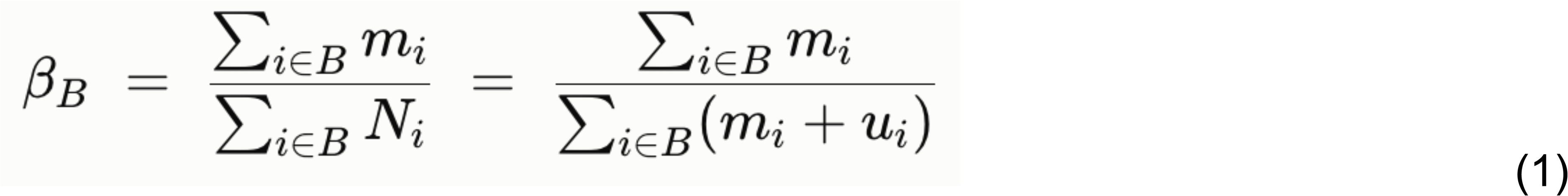

Where

m_i_ = number of methylated reads at locus i

u_i_ = number of unmethylated reads at locus i

N_i_ = m_i_+u_i_ = total coverage at locus i

For clustering, 250kb bins are utilized. Bins missing more than 80% of cells are removed, and remaining missing values are imputed by k-nearest-neighbor imputation(impute v1.80.0, k = 10). The imputed matrix is column-scaled and decomposed by singular value decomposition. For GM12878 and mixed cell lines, no batch effects are detected with raw singular vectors. For mouse cortex and meningioma samples, batch correction is applied with Harmony(v1.2.4)^36^ using samples or library preparation batch as the covariate, respectively. Cells are embedded in two dimensions by UMAP(V0.2.10.0)^37^ and clustered by the leiden algorithm(igraph v2.0.3) on a k-nearest-neighbour graph (cccd v1.6).

### Analysis of Accessibility data

For GCH accessibility, per-cell accessibility levels for 250kb bins and genomic bins are calculated based on the same calculation as HCG methylation. For clustering, 250kb bins are utilized. Bins missing more than 50% of cells are removed and the remaining matrix is quantile normalized across cells so every cell shares common value distribution, correcting for difference in global accessibility and coverage depth. Missing data is imputed by k-nearest-neighbor imputation with k=10, followed by column scaled SVD. For mouse cortex and meningioma samples, batch correction is applied on samples or library preparation batch as the covariate, respectively, and clustered by leiden and visualized by UMAP.

### Analysis of 3D genome data

Per-cell chromatin contacts are binned into sparse contact matrix with 250kb resolution using hicluster generatematrix-cell (scHiCluster v1.3.5.dev22+gd566046).^38^ Denser contact matrix is imputed using linear convolution followed by random walk with restart by hicluster impute-cell with parameter “--pad 1 --std 1 --rp 0.5 --mode pad1_std1_rp0.5_sqrtvc”. Low dimensional representation is created using embed-concatcell-chr(--res 250000 --dist 10000000 --dim 50) and embed-mergechr(--dim 20), yielding 20-dimensional representation for each cell. For mouse cortex and meningioma samples, this embedding is batch corrected with Harmony using samples or library preparation batch as the covariate, respectively. The corrected matrix is utilized both to construct k-nearest-neighbor for leiden clustering and to compute two-dimensional embedding with UMAP.

Loops are called for single cell data in 25kb resolution using impute-cell (--pad 2 --output_dist 10050000 --window_size 30000000 --step_size 10000000, scHiCluster v1.3.5.dev17+gda98594). Then each single cell is locally background normalized(loop-bkg-cell). Then cell matrices are aggregated per cell type with loop-sumcell-chr (distance-trimmed normalization, contacts 50 kb–10 Mb, pad 5). The loops are called for each cell type with hicluster loop-mergechr in scHiCluster.

All loops called from cell types are merged together. Differential loop is called in the following way. The imputed matrix is denoted as Q, and loop-bkg-cell derived two types of normalized matrix. One is E, which applies normalization against genomic-distance decay on Q. Another is T, background normalization applied on (E) Per-cell Q, E and T matrices are aggregated within cell type with a custom script, which records for each pixel the mean and the mean of squares across cells together with the number of cells, stored as cooler files. At each pixel a one-way ANOVA is computed with cell types as groups and individual cells as observations, F = (SST/SSW − 1) × (N − k)/(k − 1), where SSW is the pooled within-cell-type sum of squares, SST the total sum of squares, N the total number of cells and k the number of cell types, so that differences between cell types are evaluated against cell-to-cell variability within each type rather than against a single difference between pooled profiles. The statistic is computed independently on the imputed contact matrix (Q) and the local-enrichment matrix (T), excluding pixels overlapping the ENCODE blacklist extended by seven bins and pixels outside a genomic separation of 125 kb to 12.5 Mb, and each candidate loop is annotated with the F values at its own pixel. Loops are considered differential when the z-scores of both the Q and T statistics, computed across all candidate loops, fall in the upper 15% tail and when the loop spans 100 kb to 4.95 Mb with both anchors at least ten bins from the chromosome ends. Because the ANOVA is an omnibus test and therefore directionless, cell-type-specific loops are extracted in a second step from the per-cell-type means: a loop is assigned to a cell type when its mean Q and mean T in that cell type exceed the corresponding means across the remaining cell types by factors of 1.2 and 1.5 respectively, so that a difference in imputed contact strength is retained only when it is also supported after local-background correction.

Concordance between 3D genome data of single cell NOMe-HiC and other data like bulk NOMe-HiC and *in-situ* HiC is calculated with the stratum-adjusted correlation coefficient (SCC) implemented in HiCRep (v0.2.6)^39^, using cooler v0.10.3^40^ for 1Mb, 500kb, and 250kb resolution.

### Joint analysis

Each column of Harmony-corrected embedding of three modalities utilized for UMAP creation are z-score normalized and concatenated together. The whole matrix is projected onto its principal components. The resulting coordinates are embedded into two dimensions using UMAP.

### Cell type annotation

Cell type annotations for three datasets are done in different ways.

For mixed cell lines, there are two separated clusters, and per-cluster pseudobulk methylation profiles are calculated for shared 250kb bin and correlated with bulk WGBS reference for GM12878 and IMR90. Each cluster is assigned to the reference with the higher correlation. Furthermore, cell type annotation is confirmed by comparing all three modalities to ground truth biological data. For methylation, differentially methylated regions between GM12878 and IMR90 were called de novo from bulk WGBS with metilene^41^ with parameters “-a GM12878 -b IMR90 -f 1 -c 2 -M 300 -m 10 -d 0.1 -X 1 -Y 1 -t 8”, which yield 213578 candidate and 76126 significant DMRs. Those regions are further subset with q < 0.05, |Δβ| ≥ 0.1, and ≥ 10 CpGs. Pseudobulk methylation level of each region is calculated with following formula:

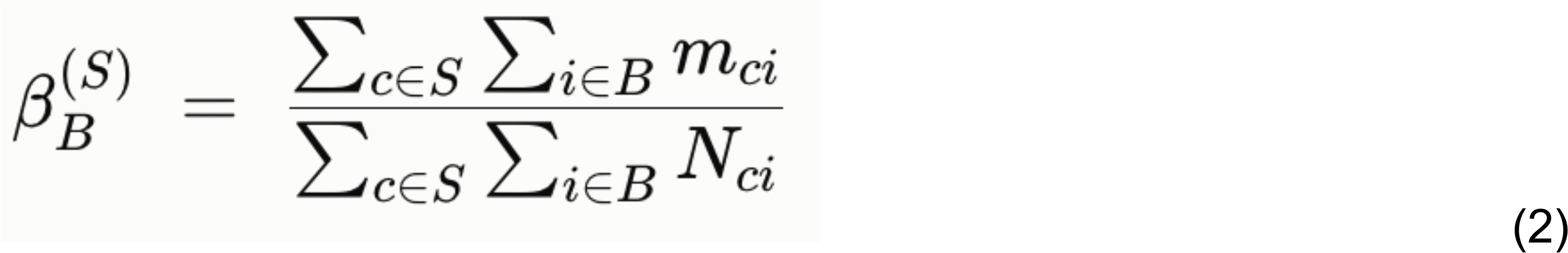

where

m_ci_ = number of methylated reads at locus i for cell c

N_ci_ = total coverage at locus i for cell c

For final figure, 200 DMRs per direction that have ≥ 20 pooled reads in both cell types with largest single cell |Δβ| are plotted to show cell type specific methylation. For accessibility, bulk ATAC-seq signal for GM12878 and IMR90 is binned to 250kb. Two samples are log1p transformed and z-score normalized, and top 1000 bins with largest absolute difference are plotted along with pseudobulk GCH accessibility of two cell types for the same set of bins. For 3D genome, .hic file of in-situ HiC sequencing of GM12878 and IMR90 are downloaded, and GM12878 sample is subsetted to match sequencing depth of IMR90. Then loops are called independently for two samples using HICCUPS(juicer_tools 2.20.00, GPU implementation)^42^ at 25kb resolution using SCALE normalized matrix, FDR <= 0.1, peak width 1, window width 3, post-processing thresholds 0.02, 1.5, 1.75, 2, and a merge distance of 50 kb. Union of called peaks for two samples are generated, and contact strength of each cell type against selected loops are calculated the same way as loop calling step for single cell data.

For the mouse cortex, cell type was annotated by clustering results from HCG methylation with 250kb bins. Cells were deliberately over-clustered so that rare populations would resolve into their own clusters rather than being absorbed into abundant neighbours: a k-nearest-neighbour graph (k = 15) was built on the nine Harmony components and partitioned by the Leiden algorithm optimising modularity (resolution = 2.0, 5 iterations, random seed 42), yielding 21 clusters. Each cluster was then assigned cell type by checking methylation level of marker genes of cell types in mouse cortex, and the highest scored marker genes’ cell type is assigned to the cluster.

For meningioma, first we did copy-number inference utilizing the properly paired, primary, MAPQ ≥ 30 read pairs of every cell passing quality control by assigning count of fragments in each 1Mb bin. Sex chromosomes are excluded and bins lacking coverage in more than 30% of cells are masked. Each cell’s counts are divided by median count over its covered bins to eliminate coverage variance of each cell. Then cells are separated with copy number information utilizing chromosome 22q, which carries NF2 and is recurrently lost in meningioma, and to chromosome 1p, the most frequent co-occurring alteration. Per arm mean level aggregating bins included in arm are calculated, and a two-component Gaussian mixture model is fitted to this distribution. The separation threshold is placed at the valley between two components, assigning each cell a state for that arm. By combining two arms for cell state assignment, the cells are separated into three copy-number groups: cells with both arms intact, cells with 22q loss alone, and cells with both 22q and 1p loss. With this copy-number group, cells are separated into malignant cells and non-malignant cells. To identify the cell type of non-malignant cells, we utilized reference based methylation deconvolution. Cells are pooled to tumor and non-tumor groups by merging aligned bam files. Bam files are converted to fragment-level methylation (PAT) format with wgbstools bam2pat, utilizing properly paired reads by passing parameter “--inlcude_flags 3”. Cell type deconvolution is then applied with uxm deconv with Atlas.U25.l4.hg38.monofixed_newoligo_micro40.tsv as atlas. Since components shared between the pools are uninformative, cell type of non-tumor cell is determined by subtracting cell type composition predicted for non-tumor cells by tumor cells, which gives final annotation of non-tumor cell cluster as macrophage.

### Sequencing Saturation

To assess if libraries are sequenced to saturation, reads are randomly subsampled for GM12878 cell line sample at fraction of 5%, 10%, 20%, 40%, 60%, and 80%. The whole analysis pipeline is run on different subset levels for each cell. Four measures were tracked per cell and depth: covered HCG and GCH loci, cis contacts, and cis contacts separated by more than 1 kb. Median values across cells were fitted with a rectangular-hyperbola saturation model Y(N) = Y_max·N/(K + N), where N is the median number of fragments per cell.

### Benchmark

scNOMe-HiC was benchmarked against six published single-cell methods spanning chromatin conformation, DNA methylation and chromatin accessibility (Supplementary Table 3): Droplet Hi-C (Chang et al., hg38; 3,668 valid barcodes)^18^, snm3C-seq (Liu et al., mm10; 100 cells)^19^, scNOMe-seq (Pott, hg38; 23 cells)^13^, snmC-seq2 (Luo et al., mm10 subset; 96 cells)^43^, scWGBS (Smallwood et al., mm10; 51 cells)^44^ and snmCAT-seq (Luo et al., human brain, hg38; 100 cells)^45^, together with our own GM12878 scNOMe-HiC data (188 cells). Each dataset was processed from raw reads with the pipeline native to its technology — Rupture and pairtools for Droplet Hi-C, YAP for snm3C-seq and snmCAT-seq, Bismark for scNOMe-seq, snmC-seq2 and scWGBS, and Bhmem for scNOMe-HiC. Because the pipelines differ, QC metrics were defined biologically and recomputed uniformly rather than taken from each pipeline’s own report. A fragment was defined as one sequenced molecule identified by read name, so paired mates are never double-counted; a fragment was considered uniquely mapped if at least one primary, mapped, non-secondary, non-supplementary read carried that name. Duplicates were removed by position-based PCR deduplication in every dataset (samtools markdup, Picard MarkDuplicates or pairtools dedup), and uniquely-mapped counts and mapping rates are reported both before and after deduplication. The MapQ30 rate was defined as MapQ ≥ 30 fragments divided by mapped fragments. Bisulfite conversion was estimated as non-CpG methylation in the TCT trinucleotide context reported separately for chrM and for an autosome (chr21 in human, chr19 in mouse). Chromatin contacts were counted from deduplicated MapQ ≥ 30 fragments, with cis contacts, cis contacts separated by more than 1 kb, and the trans ratio defined as trans/(cis + trans). Covered cytosine loci were counted as sites with at least one read, with GCG positions removed by reference lookup so that the HCG and GCH channels are mutually exclusive.

### Long-range concordance between contact ends in scNOMe-HiC from mouse cortex

#### End posteriors

Each read pair whose mates aligned to the same chromosome with mapping quality ≥30 contributes two ends, one per mate, placed at the mate’s alignment midpoint. An end’s informative sites are the GCH (accessibility) or HCG (methylation) cytosines within the mate’s aligned span, excluding 5 bp at each read end and counting only sites on the read’s bisulfite-conversion strand (reference C on C>T reads and reference G on G>A reads); k of its n sites are unconverted (methylated). For each context, a two-component beta-binomial mixture was fitted by expectation-maximization to ends pooled over all cells (up to 10^7^ ends, subsampled evenly across cells and stratified by *n*; five restarts), and each end was assigned the posterior probability, given *k* and *n*, that it belongs to the higher-level component: accessible for GCH and methylated for HCG. Ends with at least one informative site were used. Regions in chrM, chrX, chrY and the mm10 blacklist (v2) were excluded from the cortex analyses.

#### Linked and non-linked end pairs

The two ends of a read pair form a linked pair whose distance d is the separation of their midpoints. For each linked pair, a non-linked pair was drawn from the same cell: end 1 (the end with the lower coordinate) was kept and end 2 replaced by a stand-in, an end of another read pair of the same cell lying in the same 250-kb bin as end 2, on the same side of end 1 and at a distance from end 1 within the linked pair’s distance bin, chosen uniformly at random among the candidates (up to 16 attempts). The two pairs therefore share the cell, the anchor, the partner’s locus and the distance, and differ in ligation alone. Linked pairs for which no matched controls were found were left out of the comparison. Before any calculation, each end’s posterior was centered on the mean posterior of that mark over all ends of its cell, so that differences in overall level between cells could not appear as concordance. In the stricter version of the null, a stand-in was refused if it lay within 1 kb of the end it replaced or if its own mate lay within 1 kb of the kept end, so that near-copies of a contact (other read pairs joining the same two loci, found in the same cell for a third of contacts ≥1 kb) could not stand in for it. The stricter null was used for Fig. 5c-g; Fig. 5a,b use the null without it, which reaches pairs shorter than 1 kb.

#### Ligation-junction distance analysis

To assess whether post-ligation M.CviPI labeling contributes to contact-associated epigenetic concordance, we identified the putative ligation junction for each contact end using the first DpnII restriction site in the read’s 3′ direction. For contacts with identifiable junctions, molecular separation was defined as s = d₁ + d₂, where d₁ and d₂ represent the distances from the informative cytosine sites at each contact end to their respective ligation junctions. Contacts spanning at least 10 kb were stratified by s, and Pearson correlations between end-specific GCH accessibility or HCG methylation posteriors were calculated for physically linked ends and matched nonlinked controls. Excess concordance was defined as Δr = r(linked) − r(nonlinked). Correlations between informative sites on unligated molecules were evaluated as a function of their separation along the same DNA molecule. Cis and trans contacts were examined separately to assess the consistency of junction-distance effects.

#### Sensitivity to alternative nonlinked controls

To assess the robustness of contact-associated epigenetic concordance to control selection, we compared three matching strategies (**Supplementary Fig. 15**). The first used nonlinked ends from the same nucleus, matched for genomic distance and the original partner’s 250-kb genomic bin, while excluding near-copies of the original contact. The second used the same matching procedure but permitted near-copies. The third selected nonlinked ends from other nuclei of the same cortical cell type and experimental batch, matched to the original partner’s genomic position within ±1 kb. In the cross-cell analysis, end posteriors were centered relative to the mean epigenetic level of their respective nuclei. For each strategy, excess concordance was calculated as the difference between linked and matched nonlinked correlations using the same definitions of genomic distance, regional concordance and per-cell concordance described above. The near-copy-excluding and near-copy-permitting within-cell strategies correspond to the first and second rows of Supplementary Fig. 14, respectively, whereas cross-cell position matching corresponds to the third row.

#### Concordance by distance

Distances from 100 bp to 10 Mb were divided into 40 logarithmic bins (8 per decade). For read pair *j* of cell *c*, with end posteriors *a*_j_ (end 1) and *p*_j_ (end 2) and stand-in posterior *p*′_j_, each posterior was centred on the mean posterior *m*_c_ of that mark over all ends of the cell:

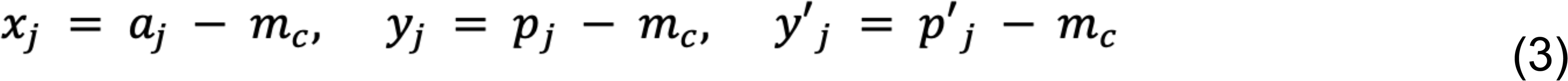

In each distance bin *b*, Pearson’s *r* between the two ends was computed from sums pooled over the *n*_b_ pairs of all cells in the bin,

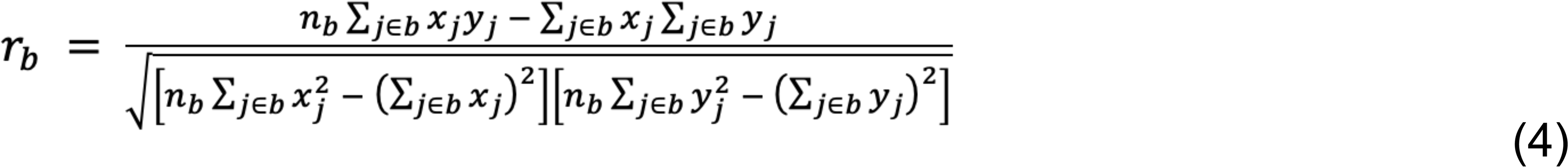

for linked pairs that found a stand-in (*r*^linked^), and with *y*′_j_ in place of *y*_j_ for their non-linked partners (*r*^non-linked^). The concordance due to the contact is their difference,

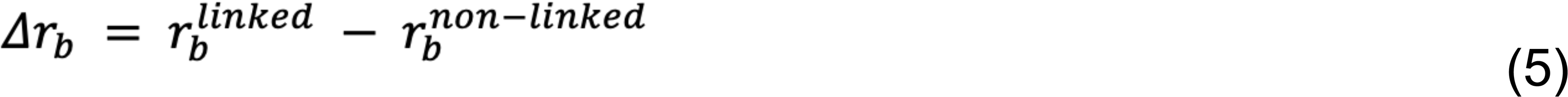

GCH–GCH and HCG–HCG used pairs with at least one informative site of that context at both ends; HCG–GCH used pairs informative in both contexts, pairing the HCG posterior of one end with the GCH posterior of the other in both orientations. Bins with fewer than 200 pairs were masked, and bins are shown where at least 10% of linked pairs found a stand-in. Intervals and *P* values came from 500 bootstrap resamples of cells, in which each cell’s sums in equation (2) were weighted by its multinomial count and Δ*r* recomputed: the 2.5th and 97.5^th^ percentiles, and a two-sided *P* = 2(1 + min(*n*_≤0_, *n*_≥0_))/(*B* + 1), where *n*_≤0_ and *n*_≥0_ count resamples with Δr ≤ 0 and ≥ 0 and B is the number of resamples, adjusted by the Benjamini–Hochberg procedure across all bins and the three measures.

#### Regional concordance

Pairs 1 kb–10 Mb apart were assigned to 10-Mb regions by the position of end 1. For each region and mark, Δ*r* was computed from sums pooled over all cells, together with a control Δ*r* (a second, independent non-linked draw against the first). Regions with at least 500 linked and 500 non-linked pairs for each mark were kept (252 regions). GCH–GCH and HCG–HCG Δ*r* were compared across regions by Pearson’s and Spearman’s correlation, with least-squares and Theil–Sen fits. Because neighboring regions are not independent, *P* came from a circular genomic permutation test^24^: the HCG profile, in genome order with chromosomes concatenated, was shifted circularly against the GCH profile by every shift of at least five regions (50 Mb), and the two-sided P was the share of shifts giving |r| at least as large as observed, with one added to the numerator and denominator. Each mark’s regional reliability was estimated as 1 − var(control Δ*r*)/var(Δ*r*), and the correlation corrected for noise as *r*/√(reliability_GCH_ × reliability_HCG_).

#### Per-cell concordance and cell types

For each cell and mark, Δ*r* was computed from the cell’s own linked and non-linked pairs 1 kb–10 Mb apart, requiring at least 100 pairs in each. Its standard error came from 200 bootstrap resamples of 10-Mb genomic blocks within the cell (blocks defined by end 1, the same weights applied to both arms, at least five blocks), giving *z* = Δ*r*/s.e., a one-sided *P* (upper tail) and Benjamini–Hochberg *q* across cells for each mark. As a negative control, a second, independent non-linked draw was compared with the first in the same way. Whether most cells carry concordance was tested with a one-sided exact binomial sign test of the share of cells with Δ*r* > 0 against 50%, and differences between cell types with the Kruskal–Wallis test.

#### Concordance by genomic locations

Each end was annotated at its midpoint by four classifications. (i) A/B compartment, called for each cell type from that type’s pooled contacts ≥1 kb at 250-kb resolution: of the first three eigenvectors of the correlation matrix of log(1 + observed/expected), the one most correlated with replication timing was kept and oriented so that A is early-replicating, and cell types with fewer than 300,000 contacts took the call made from all cells. (ii) Replication timing, from three early and three late Repli-seq tracks of mouse neural precursor cells (4DN; Supplementary Table 7) averaged in 50-kb windows, early where log2(early/late) > 0. (iii) Common partially methylated domains (PMDs; Supplementary Table 7) and highly methylated domains (HMDs; Supplementary Table 7). (iv) Chromatin state, from the full-stack ChromHMM annotation of mm10 (100 states; Supplementary Table 7), grouped by defining marks into promoter (H3K4me2/3 states at and flanking transcription start sites, with H3K27ac, H3K9ac and accessibility), enhancer (H3K4me1 states with or without H3K27ac, namely active, poised and weak enhancers and enhancers within transcribed regions, together with accessible chromatin carrying few histone marks, including CTCF-enriched candidate insulators), transcribed (H3K36me3 states over gene bodies: strong and weak transcription and exon-enriched states), polycomb (all H3K27me3 states: polycomb-repressed, H3K27me3 with accessible chromatin, and bivalent promoters carrying H3K27me3 with H3K4me2/3), heterochromatin (all H3K9me3 states, including the H3K9me3/H3K36me3 state of zinc-finger gene clusters) and quiescent (states with little or no signal of any mark). States flagged as assembly-gap or repeat artifacts were left out. Contacts 1 kb–10 Mb apart with at least one informative site at both ends were used.

For contact *i* in cell *c*, with end posteriors *a*_i_ and *p*_i_ in classes *K*_1_ and *K*_2_, each end was centred on the mean posterior of the cell’s ends in its class, *μ*_c,K_, computed from all of the cell’s informative ends in that class:

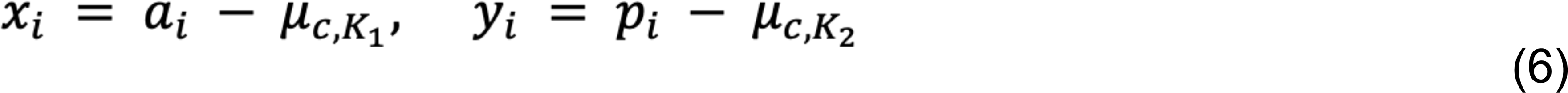

Concordance in a class pair and distance band was

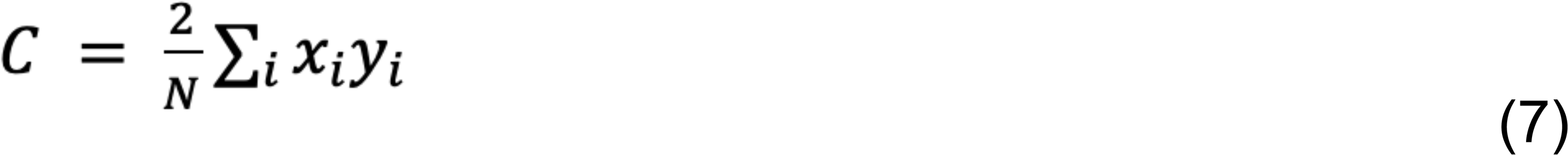

over the *N* contacts of all cells in that pair and band that found stand-ins at both ends, pooled so that each contact counts once. For ends that are simply open or closed, twice the covariance is the excess probability that the two ends agree (both open or both closed) over what their own levels predict, so *C* reads as that excess. Reshuffled links replaced each end in turn with a stand-in from the same cell, in the same class and the same 250-kb bin as the replaced end and at a distance from the kept end within the contact’s distance bin (8 per decade, without widening), with near-copies excluded as above. With *r*_i_ and *l*_i_ the centred posteriors of the stand-ins for the right and left ends,

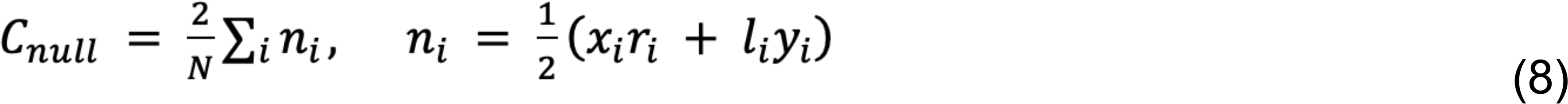

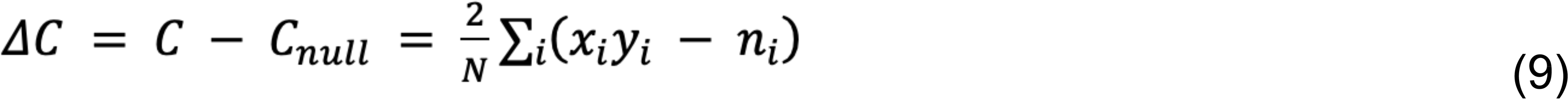

ΔC is given in percentage points (×100). A second, independent reshuffle against the first, computed in the same way, gave the control. To show which way concordance leans, the co-open share of the agreeing mass, computed from the raw (uncentred) posteriors,

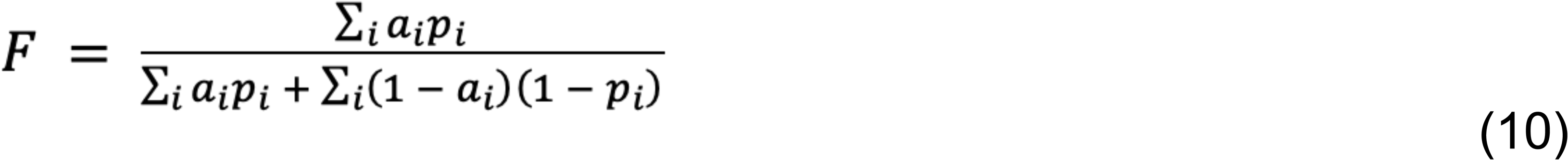

was compared with the same share over all contacts of all cells, class pairs and distances, *F*_ref_, through the weight

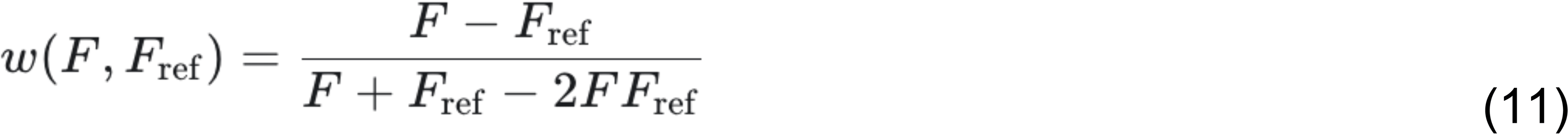

which lies between −1 and 1 and is 0 when the class pair’s agreeing ends are co-open as often as in the genome as a whole. The figures show ΔC × *w*: positive where concordant ends are more often both open (GCH) or both methylated (HCG) than genome-wide, and negative where they are more often both closed or both unmethylated. A class pair can therefore be strongly concordant and still lie near zero, if its agreeing ends lean neither way. The control was weighted likewise, from the masses of the second reshuffle. Intervals came from 500 bootstrap resamples of cells, recomputing ΔC, *F* and *F*_ref_ in each (percentile intervals). Class pairs with fewer than 500 contacts are not shown.

#### Concordance along the genome

For each 1-Mb bin, ΔC was computed from all contacts with an end in the bin (once if both ends fell in it), with reshuffled links matched on A/B compartment (the classification giving the most contacts a stand-in: 27% for accessibility and 10% for methylation), as the mean per-contact 2(xy − n1), where n1 is the contact’s reshuffled product, with standard error s.d./√n; the control was computed likewise from the second reshuffle against the first. Bins with at least 200 contacts from at least 10 cells were tested. Because concordance is positive over most of the genome, each bin was compared with the median tested bin, z = (ΔC – median ΔC)/s.e. One-sided P values for hot (upper tail) and cold (lower tail) bins were computed against a null fitted to the control map’s *z* (normal, centered at its median, with scale 1.4826 × its median absolute deviation and at least 1), adjusted by Benjamini–Hochberg, and bins with *q* < 0.05 were called hot or cold. Each bin was annotated with the share it held of A and B compartments, early and late replication, each chromatin-state group, PMDs and HMDs, CpG islands (UCSC cpgIslandExt) and the bodies of imprinted, protocadherin-cluster, olfactory-receptor and zinc-finger (Zfp) genes, and with its numbers of PMD borders and of transcription start sites (GENCODE vM25). For each annotation, enrichment was its mean over hot bins divided by its mean over all tested bins, and the same was computed for the control map’s most extreme bins (as many as there were hot bins). *P* came from a two-sided circular genomic permutation test, which shifts the hot-bin labels circularly along the tested bins in genome order by every shift of at least 50 bins (or a tenth of the bins, if fewer), with the covariance of labels and annotation as the statistic; it was adjusted by Benjamini–Hochberg across all annotations tested for each mark.

#### Between-cell-type heterogeneity in regional accessibility concordance

For each 1-Mb bin, signed long-range GCH–GCH concordance (ΔC × w) was summarized separately across the ten cortical cell types. Between-cell-type heterogeneity was evaluated using Cochran’s Q statistic, with significance calibrated against matched nonlinked controls and Benjamini–Hochberg correction across 2,362 tested bins. The 40 bins with the largest between-cell-type standard deviation were displayed as a heatmap and annotated with overlapping protein-coding genes from GENCODE vM25, with gene families collapsed. Enrichment analyses separately evaluated promoter, TSS, promoter-flanking, poised, bivalent, enhancer, transcribed, Polycomb-associated, heterochromatin and quiescent annotations, together with TSS density and CpG islands. Enrichment was calculated relative to all tested bins and assessed using the circular genomic permutation framework described above, with Benjamini–Hochberg correction across annotations. Unlike the genomic hotspot analysis in Fig. 5g, this analysis tests between-cell-type heterogeneity in the signed concordance statistic rather than the magnitude of overall concordance.

### Allele-resolved analysis of X inactivation in single cells

#### Phased variants

Heterozygous single-nucleotide variants (SNVs) with phased genotypes were taken for GM12878 (NA12878) from the 1000 Genomes high-coverage phased panel on GRCh38, with chrX phased by transmission from the parents (NA12891 and NA12892) so that hap1 is the paternal allele, and for IMR-90 from its haplotype-resolved assemblies, whose SNVs against T2T-CHM13 (called with SyRI and merged with Jasmine) were lifted to GRCh38 with UCSC’s hs1ToHg38 chain. Only biallelic SNVs were used.

#### Assigning reads to haplotypes

Reads with mapping quality ≥30 (primary, non-duplicate) were assigned a conversion strand by their more frequent mismatch type. At each phased SNV with base quality ≥20, an allele was called only when the read base was compatible with one allele and not the other under bisulfite conversion; on a C>T read, for example, a reference C can read as C or T, so a T does not distinguish the alleles of a C/T SNV. A read took the haplotype of its allele calls when all agreed. A read pair took the haplotype of its tagged read or reads, pairs whose reads disagreed or carried conflicting calls were discarded, and for methylation and accessibility levels the untagged mate of a tagged read inherited its haplotype. Cytosines within 1 bp of any SNV were excluded.

#### Inactive X and XCI strength

For each cell and haplotype, HCG methylation was pooled over the CpG islands (UCSC) of X outside PAR1 (chrX:10,000–2,781,479), escape genes and the inactive-X elements ICCE, XIST, DXZ4 and FIRRE. In GM12878, the haplotype more methylated over all cells (sites pooled, 95% bootstrap interval excluding zero) and in at least 75% of cells with ≥20 sites per haplotype was called the inactive X (Xi); this was hap1, the paternal copy. In IMR-90, in which either copy may be inactive, each cell’s Xi was the haplotype more methylated at these islands in that cell (≥20 sites per haplotype; hap1 in 49 cells, hap2 in 92). A cell’s XCI strength was its Xi − Xa methylation at these islands, with sampling s.d. √(*p*_1_(1 − *p*_1_)/*n*_1_ + *p*_2_(1 − *p*_2_)/*n*_2_), where *p*_h_ and *n*_h_ are the level and number of sites of haplotype *h*.

#### Gene classes and elements

Escape genes were the 66 genes classified as escaping X inactivation by Tukiainen et al.^30^ (XIST excluded; GENCODE v19 coordinates lifted to GRCh38; Supplementary Table 7), each extended by 10 kb, merged and kept outside PAR1. Inactivated genes were the other chrX genes of the NCBI RefSeq curated set (UCSC), extended by 10 kb, outside escape regions. X-linked elements were CpG islands (UCSC) and GM12878 promoters (PLS), enhancers (pELS and dELS) and CTCF sites (CA-CTCF) from the ENCODE v4 candidate cis-regulatory elements (ENCFF068GHQ; Supplementary Table 7).

#### Allelic methylation and accessibility

HCG and GCH levels of each haplotype were computed as methylated over informative sites on its tagged reads and mates, overall and for sites inside each element type. Xi − Xa levels at elements (Fig. 6d, top) pooled sites over cells on X outside PAR1, escape genes and the inactive-X elements, with 95% intervals from 1,000 bootstrap resamples of cells and two-sided P from a normal approximation with the bootstrap standard error. For escape and inactivated genes (Fig. 6g, left), each copy’s level was the read-weighted mean of the SNV-level values inside the class, with intervals from 1,000 bootstrap resamples of SNVs; *P* for escape against inactivated genes was from a normal approximation with the standard error taken from the interval (two-sided). The level tracks of Fig. 6b are read-weighted means of SNV-level values in 2.5-Mb bins.

#### Folding of each X copy

A contact was a tagged read pair, both of whose ends take the pair’s haplotype; within a cell, identical pairs were counted once and pairs observed with both haplotypes were dropped. Contacts ≥1 kb were used, excluding those with an end in PAR1. The copy carrying the Xi haplotype was compared with the other, and the two autosomal copies, split by the same haplotype labels, served as the control. All measures were computed from counts summed over cells: the contact-distance distribution in 0.1-decade bins, as log2 of the Xi’s over the Xa’s share of contacts per bin (Fig. 6c); the share of contacts ≥1 Mb among contacts ≥20 kb; the compartment correlation, Pearson’s r of the GM12878 compartment eigenvector (4DN 4DNFILYQ1PAY; 250 kb) at the two ends of contacts ≥2 Mb, each contact counted in both orders; and DXZ4 crossing, log2 of the observed number of contacts ≥1 Mb spanning the position nearest DXZ4’s midpoint (115.8 Mb) over the number expected if each contact kept its length and was placed uniformly at random along X outside PAR1. The same ratio at 1-Mb steps along X gave the spanning track of Fig. 6b, and the partner-compartment track was the mean compartment value at the far ends of each bin’s contacts ≥2 Mb, relative to that copy’s mean along X. The contact maps of Fig. 6b pooled contacts within X into 2.5-Mb bins, smoothed with a Gaussian kernel (σ = 1 bin) and divided by each copy’s total chrX contacts. At elements (Fig. 6d, bottom), the share of contacts ≥1 Mb was computed among contacts ≥20 kb with an end within 100 bp of an element (both ends outside escape regions), and for gene classes (Fig. 6g, right) among contacts ≥20 kb with an end in the class. Xi − Xa differences had 95% intervals from 1,000 bootstrap resamples of cells and two-sided P from a normal approximation with the bootstrap standard error. In IMR-90, the same cells and resamples were used to compare the copies both oriented by each cell’s Xi and as hap1 against hap2, the comparison available to bulk data (Fig. 6e).

#### XCI strength strata

GM12878 cells with a measurable strength (426 of 469) were divided into quartiles of strength. Xi − Xa was computed in each quartile, with its own bootstrap, and a least-squares line was fitted to the quartiles’ differences against their mean strength. *P* came from 200 permutations of strength among cells, rebuilding the quartiles each time, as the share of permutations whose slope was at least as large in absolute value as observed (two-sided), with one added to the numerator and denominator. The spread expected from site sampling alone was the mean, over cells, of normal densities centred at the mean strength with each cell’s sampling s.d.

#### Concordance on X and the copy-mixing expectation

The excess concordance of X over the autosomes, ΔC_X_ − ΔC_autosomes_, was computed with the two copies pooled, for contacts with both ends on X outside PAR1 and escape genes, against reshuffled partners from other cells of the same line and sex, at the partner’s 250-kb bin and distance (4 distance bins per decade, widened by up to two bins where needed), in bands of 1–10 kb, 10–100 kb, 0.1–1 Mb and 1–10 Mb, with 95% intervals from 500 paired bootstrap resamples of cells. Pooling the copies produces an excess by itself wherever the copies differ in level: a contact’s two ends lie on one copy, whereas reshuffled partners come from either copy, so a contact whose ends differ between the copies by *δ*_a_ and *δ*_p_ is expected to show ΔC = ½*δ*_a_*δ*_p_, and contacts at distance *s* an excess of ½E[*δ*(*x*)*δ*(*x* + *s*)]. This expectation was estimated from GM12878’s per-SNV Xi − Xa levels (HCG or GCH; phased SNVs on X outside PAR1 and escape genes, and on the autosomes as reference) by averaging ½*δ*_i_*δ*_j_ over SNV pairs in 0.1-decade distance bins, subtracting the autosomal value and averaging the bins within each band weighted by the number of X contacts per bin, with no fitted parameter. Its 95% interval came from 500 bootstrap resamples of 5-Mb blocks of SNVs, X and autosomes resampled independently. *P* for the observed against the expected excess was from a two-sided *z*-test with standard errors derived from the two intervals, taken as independent.

#### Concordance on each copy

For GCH–GCH concordance per copy, each cell was split into units (its Xi, its Xa, and the autosomal copies carrying the Xi’s and the Xa’s haplotype), each treated as a cell of its own, so that non-linked partners were drawn from the same cell and the same copy, with near-copies excluded and posteriors centred on the unit’s mean; X contacts with an end in PAR1 or an escape gene were excluded, and ends with at least one informative site were used. Δ*r* was computed in distance bands (1–10 kb, 10–100 kb, 0.1–1 Mb and 1–10 Mb) from sums pooled over cells, bands with fewer than 50 pairs being left blank. Comparisons between units (X against autosomes; Xi against Xa) were tested with 500 bootstrap resamples of cells, the same weights applied to all units of a cell, giving the two-sided *P* defined above for Fig. 5a.

### Statistics and software

Cells were the unit of resampling throughout, because the many contacts of one cell are not independent observations. Unless stated otherwise, intervals are 95% bootstrap percentile intervals and *P* values are two-sided; each test is named in the figure legends. Multiple testing was controlled with the Benjamini–Hochberg procedure. The smallest *P* a resampling test can return is set by its number of resamples (2/(*B* + 1) for the bootstrap tests, 1/201 for the permutation test of Fig. 6f and about 1/244 for the circular genomic permutation test of Fig. 5b.

During the final stage of data analysis, Claude Code (Anthropic; Opus 4.8–5.5, *Max*) was used to assist with computational analysis and code development. Claude (Anthropic; Opus 5.5, *Extra*) and ChatGPT (OpenAI; 6.0 Astra and 6.1 Terra *Extra*) were used to improve the clarity, grammar, and presentation of the manuscript. All AI-assisted analytical outputs and manuscript revisions were reviewed and verified by the authors, who take full responsibility for the accuracy of the analyses, scientific interpretations, and final manuscript.

## Data availability

The scNOMe-HiC sequencing datasets generated in this study, including human GM12878 and IMR-90 cell lines, and frozen mouse cortex and primary human meningiomas, have been deposited in the Gene Expression Omnibus (GEO) under accession number GSE346089 (reviewer token: ibixkkgwdfsvjax), with raw sequencing reads available through the Sequence Read Archive (SRA). The raw scNOMe-HiC sequencing data generated from the primary human meningiomas have been deposited in the European Genome-phenome Archive (EGA) with controlled access under accession code (EGAD50000003253). Sharing of data with qualified external researchers may be permissible with approval from the IRB and regulatory oversight agents once an appropriate Data Use Agreement (DUA) between institutions is in place upon reasonable request to the corresponding authors. The corresponding authors will generally respond to data access requests within 1 week. The DUA restricts data use to approved research purposes and prohibits unauthorized sharing. Once granted, access has no time restriction. The raw sequencing data are protected by data privacy laws. Processed DNA methylation, chromatin accessibility and chromatin contact data, together with cell annotations, are available in GEO.

Previously published sequencing datasets and publicly available reference resources used for benchmarking, genomic annotation and allele-resolved analyses were obtained from the original publications and associated repositories, as detailed in Supplementary Tables 3 and 7.

## Code availability

The computational pipelines developed for processing and analyzing scNOMe-HiC data are available at GitHub (https://github.com/epifluidlab/sc_NOMeHiC_pipeline, https://github.com/epifluidlab/bisulfiteHic, https://github.com/epifluidlab/scNOMe-HiC.git and https://github.com/epifluidlab/meth_concord.git). These include workflows for DNA methylation and chromatin accessibility quantification, chromatin contact processing, single-cell multimodal integration, contact-associated epigenetic concordance analysis, genomic-context-matched null models and allele-resolved X-chromosome analysis. Scripts used to generate the main and supplementary figures are also available in the repository. Installation instructions, software dependencies and example workflows are provided to facilitate reproducibility.

## Acknowledgements

This research was supported in part through the computational resources and staff contributions provided for the Quest high performance computing facility at Northwestern University, which is jointly supported by the Office of the Provost, the Office for Research, and Northwestern University Information Technology. This research was also supported in part through the computational resources and staff contributions provided by the Genomics Compute Cluster, which is jointly supported by the Feinberg School of Medicine, the Center for Genetic Medicine, and Feinberg’s Department of Biochemistry and Molecular Genetics, the Office of the Provost, the Office for Research, and Northwestern Information Technology. The Genomics Compute Cluster is part of Quest, Northwestern University’s high performance computing facility, with the purpose to advance research in genomics.

## Author contributions

Y.L. and L.W. conceived and designed the study. H.F. and L.W. developed and optimized the scNOMe-HiC experimental protocol. H.F., L.W., M.Y., and M.G. performed cell culture, nuclei isolation, library preparation and sequencing experiments. Y.M., Y.L., Z.L., E.T., and A.Y. performed the computational analysis with input from H.F., L.W., M.Y., and F.Y.. M.Y. contributed human meningioma specimens and associated clinical information. Y.L., L.W., and F.Y. supervised the study and acquired funding. Y.M., H.F., and Y.L. wrote the manuscript with input from all authors. All authors reviewed and approved the final manuscript.

## Ethics approval and consent to participate

Deidentified human meningioma tissues were acquired from the Northwestern University Nervous System Tumor Bank. Tumor collection was performed under an IRB approved protocol (STU00095863), and written informed consent for molecular research studies was obtained from all participants.

## Consent for publication

All authors read and approved the manuscript for review.

