## Supplementary Materials for "Joint single-cell profiling of DNA methylation, chromatin accessibility, and 3D genome architecture reveals pervasive and context-dependent epigenetic concordance across long-range contacts"

This file contains:



**Supplementary Figure 1.** Benchmarking of scNOMe-HiC against existing single-cell methylation, accessibility, and 3C technologies

**Supplementary Figure 2.** Pseudobulk scNOMe-HiC agrees with mono-omic reference assays across all three modalities

**Supplementary Figure 3.** scNOMe-HiC recovers expected chromatin signatures at CTCF sites and promoters

**Supplementary Figure 4.** Single-cytosine signal distributions and species-mixing assessment of library purity

**Supplementary Figure 5.** Feature recovery saturates with sequencing depth in GM12878

**Supplementary Figure 6.** GCY-derived chromatin accessibility recapitulates cortical cell-type identities

**Supplementary Figure 7.** Reproducibility of scNOMe-HiC across biological replicates of mouse cortex

**Supplementary Figure 8.** Quality control and batch diagnostics on the integrated three-modality embedding

**Supplementary Figure 9.** Cell clustering with different modalities and consensus with copy number clustering

**Supplementary Figure 10.** Measuring long-range concordance in single cells

**Supplementary Figure 11.** Informative-site content of read pairs at increasing genomic separation

**Supplementary Figure 12.** GCY-based accessibility analysis supports pervasive contact-associated concordance in mouse cortical nuclei

**Supplementary Figure 13.** Junction-distance analysis distinguishes localized post-ligation accessibility effects from pervasive contact-associated epigenetic concordance

**Supplementary Figure 14.** Pervasive contact-associated epigenetic concordance in human cell lines and primary meningiomas

**Supplementary Figure 15.** Long-range concordance under three non-linked controls

**Supplementary Figure 16.** Figure 5 panels under the other within-cell control

**Supplementary Figure 17.** Baseline allele-specific epigenetic differences and contact-associated concordance on chromosome X

**Supplementary Table 1**. Comparison of methods jointly profiling 3D genome contacts and epigenetic modalities

**Supplementary Table 2**. Sequencing and quality-control metrics for individual GM12878 nuclei

**Supplementary Table 3**. Published single-cell datasets used for benchmarking scNOMe-HiC

**Supplementary Table 4**. Sequencing and quality-control metrics for individual nuclei in the GM12878 and IMR-90 mixture

**Supplementary Table 5**. Sequencing and quality-control metrics for individual mouse cortex nuclei

**Supplementary Table 6**. Sequencing and quality-control metrics for individual primary meningioma nuclei

**Supplementary Table 7**. Reference genomes, genomic annotations and publicly available datasets used in this study



*Supplementary Tables 1–7 are provided as a separate Excel file, one sheet per table.*

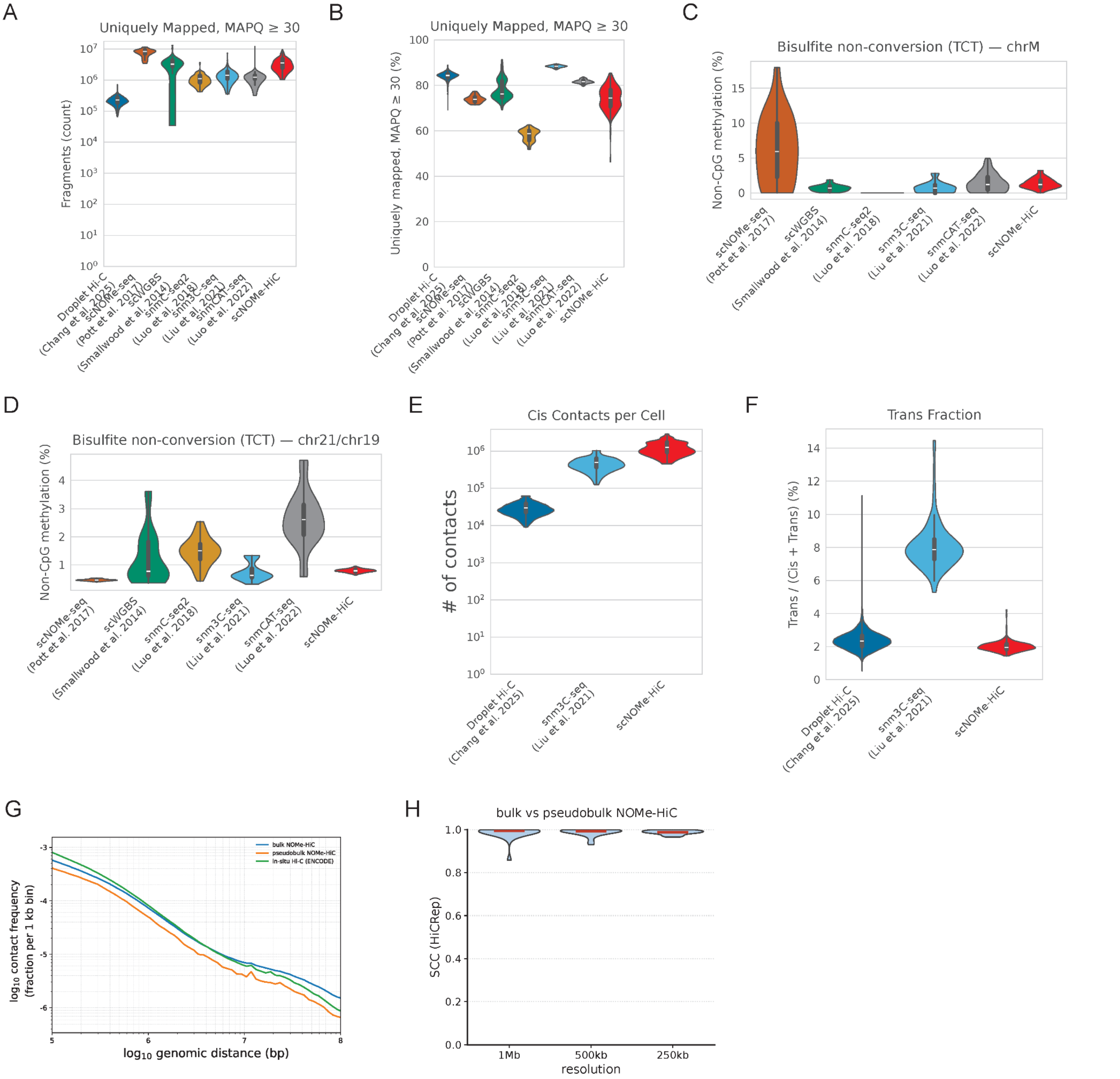



**Supplementary Figure 1. Benchmarking of scNOMe-HiC against existing single-cell methylation, accessibility, and 3C technologies.** **(A)** Violin plot comparing the number of uniquely mapped reads in each cell or nucleus by different single-cell or single-nucleus sequencing technologies. **(B)** Violin plot comparing the rate of uniquely mapped reads in each cell or nucleus by different single-cell or single-nucleus sequencing technologies. **(C)** Violin plot comparing the bisulfite incomplete conversion rate of mitochondria chromosome in each cell or nucleus by different single-cell or single-nucleus sequencing technologies that capture CpG methylation. **(D)** Violin plot comparing the bisulfite incomplete conversion rate of autosome (chromosome 19 for mouse cells, chromosome 21 for human cells) in each cell or nucleus by different single-cell or single-nucleus sequencing technologies that capture CpG methylation. **(E)** Violin plot comparing the number of cis contact detected in each cell or nucleus by different single-cell or single-nucleus sequencing technologies that capture

3D genome interaction. **(F)** Violin plot comparing the trans contact fraction in each cell or nucleus by different single-cell or single-nucleus sequencing technologies that capture 3D genome interaction. **(G)** log-log plot showing contact frequency at different genomic distances. **(H)** Distribution of SCC value calculated between single cell NOMe-HiC and bulk NOMe-HiC in 1Mb, 500kb, and 250kb resolutions.

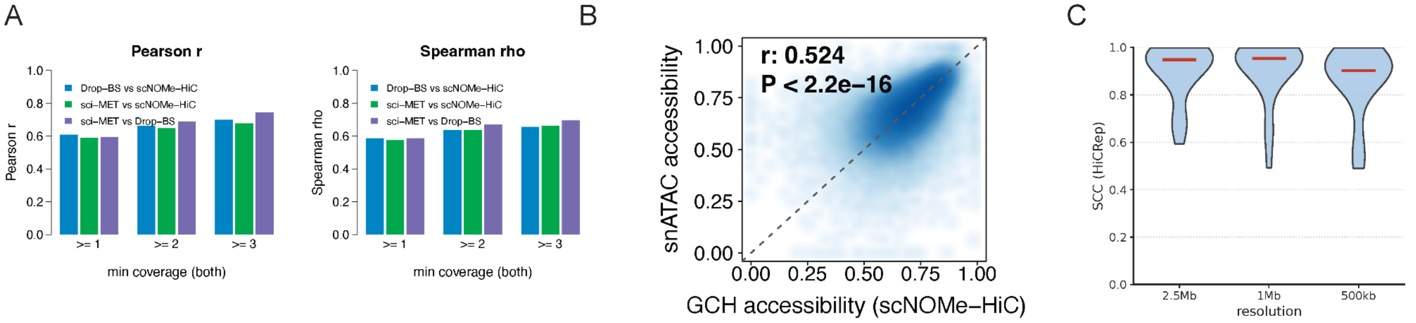



**Supplementary Figure 2. Pseudobulk scNOMe-HiC agrees with mono-omic reference assays across all three modalities.** **(A)** Bar plot of Pearson r and Spearman rho correlation of Drop-BS, scNOMe-HiC, and sci-MET at different thresholds of coverage. **(B)** Density scatterplot of per-peak quantile-normalized GCH accessibility (scNOMe-HiC) vs snATAC signal across GM12878 DNase peaks (n = 54,010). **(C)** Violin plots of HiCRep SCC between GM12878 pseudobulk scNOMe-HiC and sci-Hi-C contact maps at 2.5 Mb, 1 Mb, and 500 kb resolution.

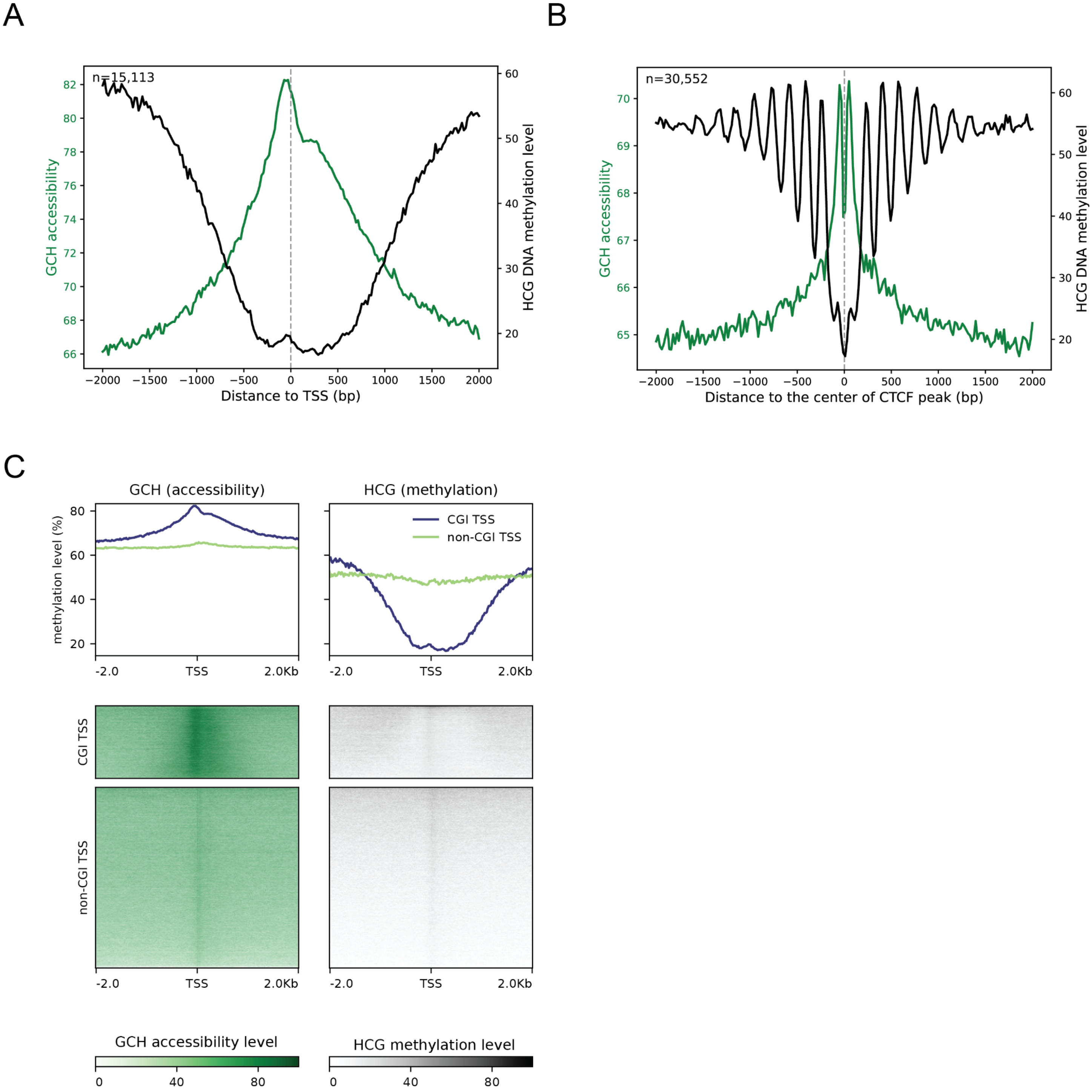


**Supplementary Figure 3. scNOMe-HiC recovers expected chromatin signatures at CTCF sites and promoters.** **(A)** Mean HCG methylation (black, right axis) and GCH accessibility (left, green axis) signals centered on GENCODE v45 transcription start sites that overlap a UCSC CpG island. **(B)** Mean HCG methylation (black, right axis) and GCH accessibility (left, green axis) signals centered on GM12878 CTCF ChIP-seq peaks that lie more than 2kb away from an annotated TSS. **(C)** Top left: mean GCH accessibility signals on TSS that overlap a UCSC CpG island (blue) and TSS that has no CpG islands in 2kb (green). Bottom left: Heatmap showing GCH accessibility signal strength on each single TSS region. Top right: mean HCG methylation signals on TSS that overlap a UCSC CpG island (blue) and TSS that has no CpG islands in 2kb (green). Bottom right: Heatmap showing HCG methylation signal strength on each single TSS region.

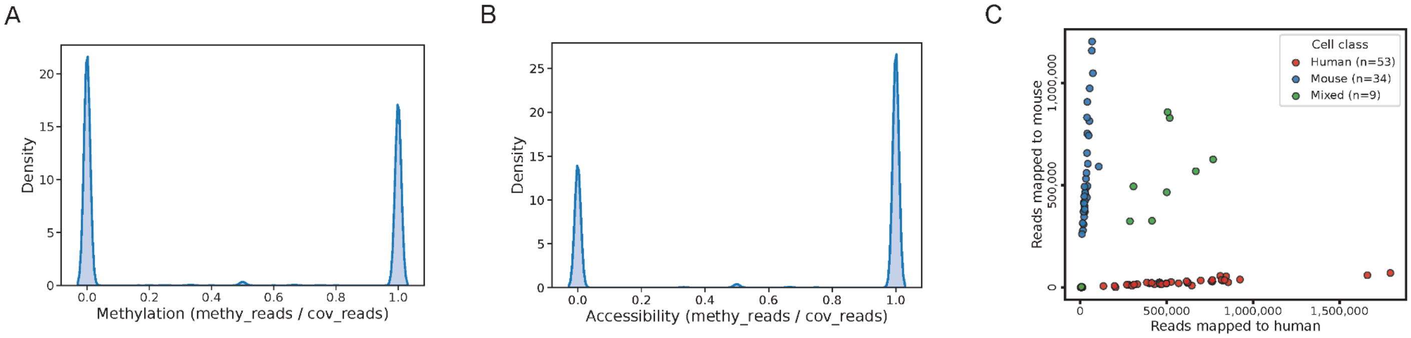


**Supplementary Figure 4. Single-cytosine signal distributions and species-mixing assessment of library purity.** **(A)** Distribution of HCG methylation level of each single loci for GM12878 cell line. **(B)** Distribution of GCH accessibility level of each single loci for GM12878 cell line. **(C)** Barnyard plot of the GM_F123 species-mixing library. Each point is one cell, plotted by reads assigned to human versus mouse contigs after alignment to a combined hg38 + mm10 reference (Methods). Color indicates the per-cell human read fraction: red, Human (≥ 0.80); blue, Mouse (≤ 0.20); green, Mixed (candidate doublets).

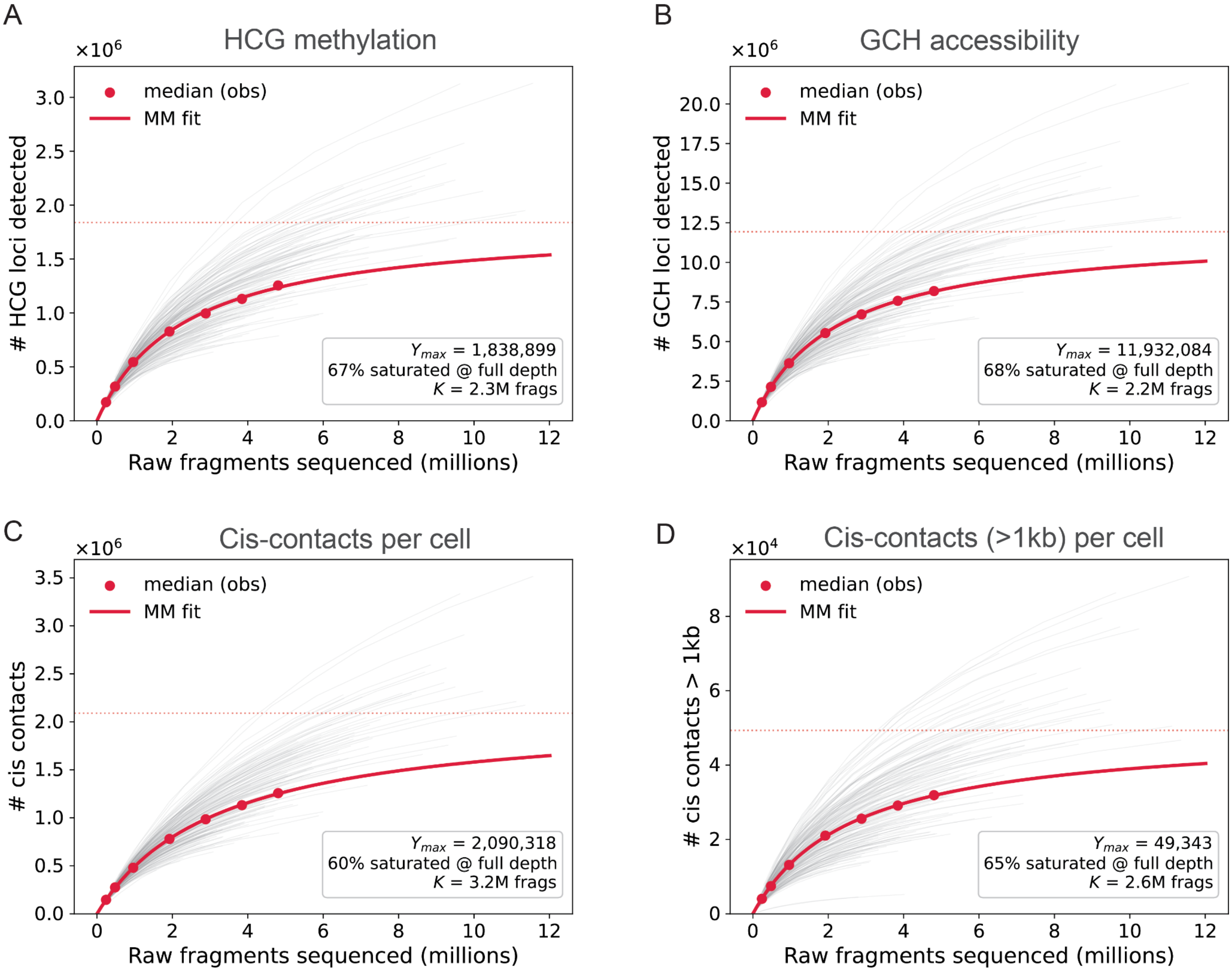


**Supplementary Figure 5. Feature recovery saturates with sequencing depth in GM12878.** Yield versus sequencing depth for 180 QC-passing GM12878 cells, obtained by subsampling each cell’s reads to 5–100% of its raw depth and repeating processing at each depth (Methods). **(A)** HCG methylation loci detected, **(B)** GCH accessibility loci detected, **(C)** cis Hi-C contacts, **(D)** cis contacts > 1 kb. Grey lines, individual cells; red points, median across cells at each subsampling level; red curve, Michaelis–Menten fit to the medians; dotted line, fitted asymptote $Y_{max}$. Insets give $Y_{max}$, the percentage of $Y_{max}$ reached at full depth, and the half-saturation constant $K$.

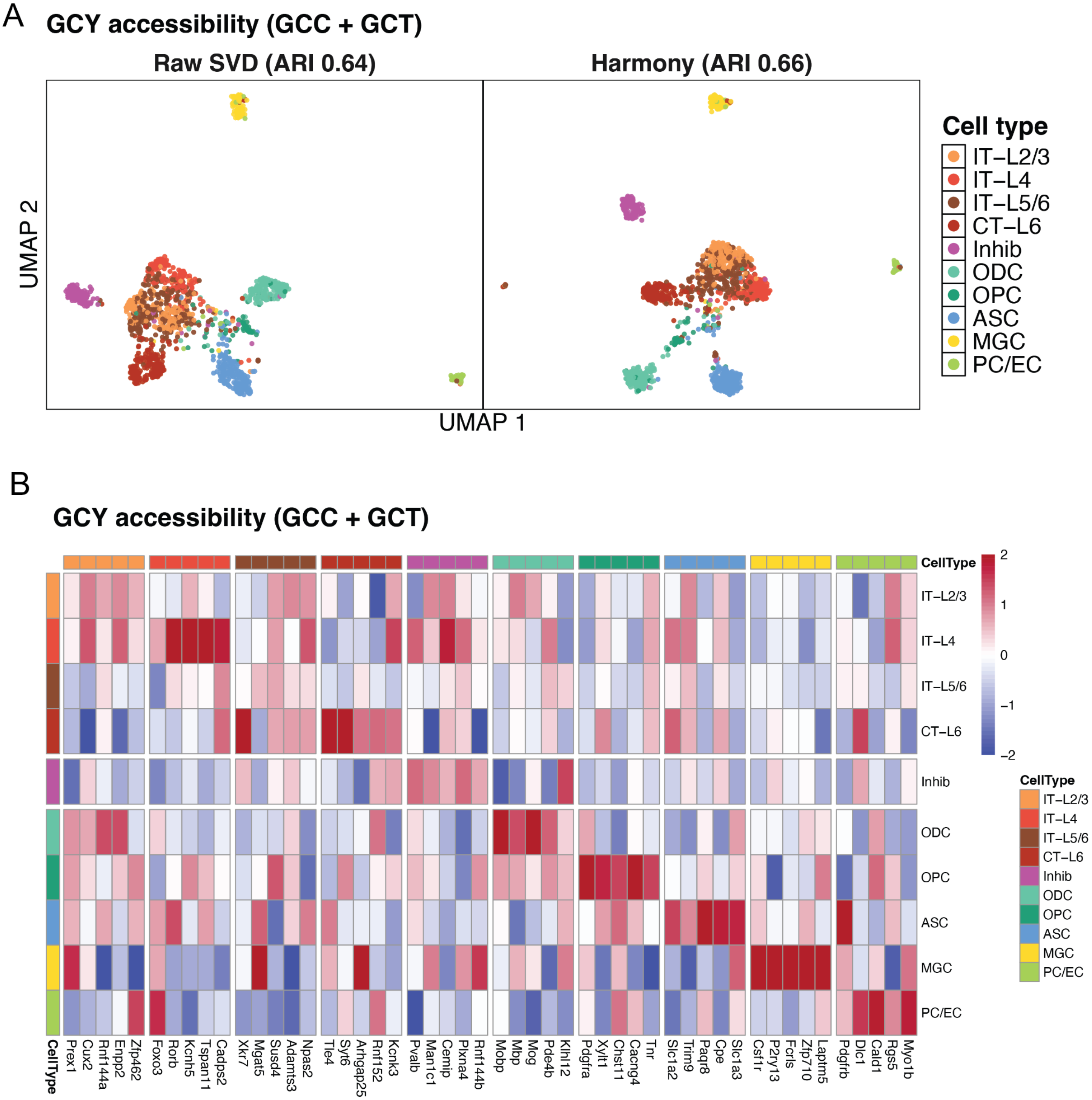


**Supplementary Figure 6. GCY-derived chromatin accessibility recapitulates cortical cell-type identities.** **A**, UMAP embeddings of 1,577 mouse cortical nuclei based on chromatin accessibility measured at GCY (GCC and GCT) sites, shown before (raw SVD) and after Harmony batch correction. Nuclei are colored according to the ten cortical cell populations identified by joint multiomic integration. GCY-based embeddings recover major neuronal and non-neuronal populations, with adjusted Rand indices (ARIs) of 0.64 before and 0.66 after Harmony correction relative to the joint cell-type assignments. **B**, Heatmap of GCY-derived chromatin accessibility at representative cell-type marker genes across the ten cortical populations. Rows represent cell populations and columns represent marker genes, grouped by their associated cell types. Colors indicate scaled accessibility values, highlighting population-specific accessibility patterns consistent with the cell-type assignments obtained from joint multiomic integration..

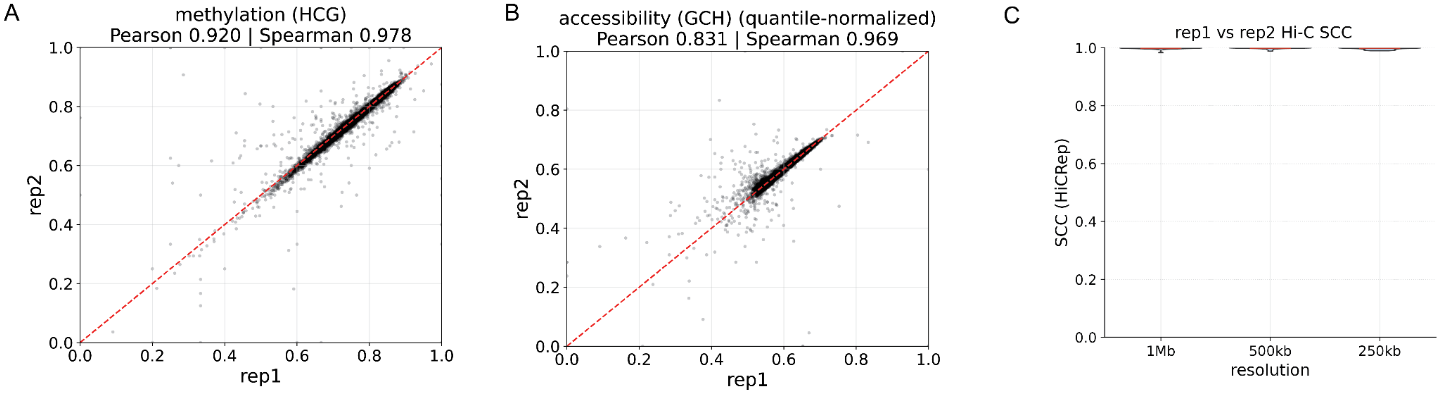



**Supplementary Figure 7. Reproducibility of scNOMe-HiC across biological replicates of mouse cortex.** **(A)** Concordance of HCG methylation for 250kb bins in two biological replicates of mouse cortex. **(B)** Concordance of quantile normalized GCH accessibility for 250kb bins in two biological replicates of mouse cortex. **(C)** Concordance of 3D genome for 1Mb, 500kb, and 250kb resolution in two biological replicates of mouse cortex.

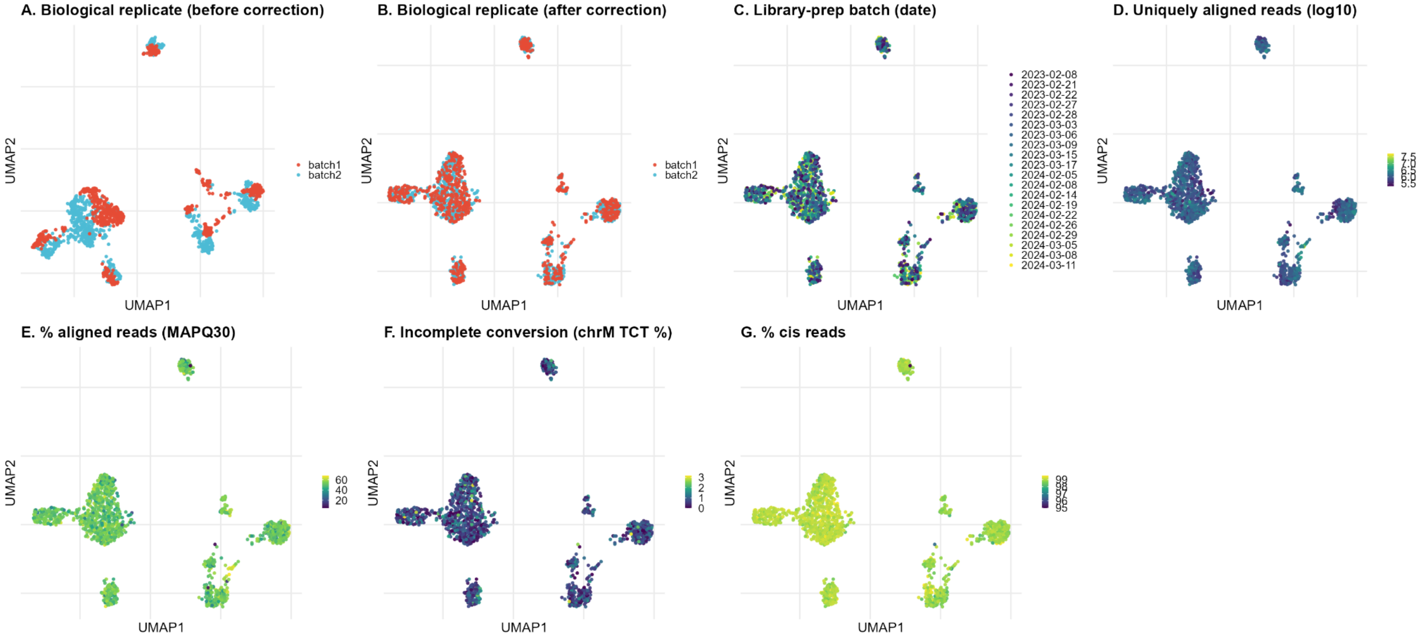


**Supplementary Figure 8. Quality-control and batch diagnostics on the integrated three-modality embedding.** UMAP of mouse cortex sample (n = 1,577 cells) with cells colored by a technical or per-cell quality control covariate. **(A, B)** Biological replicate, shown on uncorrected joint embedding built from raw per-modality SVDs (A) and after Harmony batch correction (B); the replicate-driven separation visible in A is removed in B. **(C)** Library preparation batch. **(D)** Uniquely aligned reads per cell ($\log_{10}$; MAPQ ≥ 30). **(E)** Fraction of reads uniquely aligned (MAPQ ≥ 30). **(F)** Bisulfite incomplete-conversion rate, estimated from TCT methylation on the mitochondrial genome (chrM). **(G)** Fraction of cis (intra-chromosomal) contacts. No per-cell QC metric (C–G) organizes the embedding, indicating that its structure reflects biological rather than technical variation.

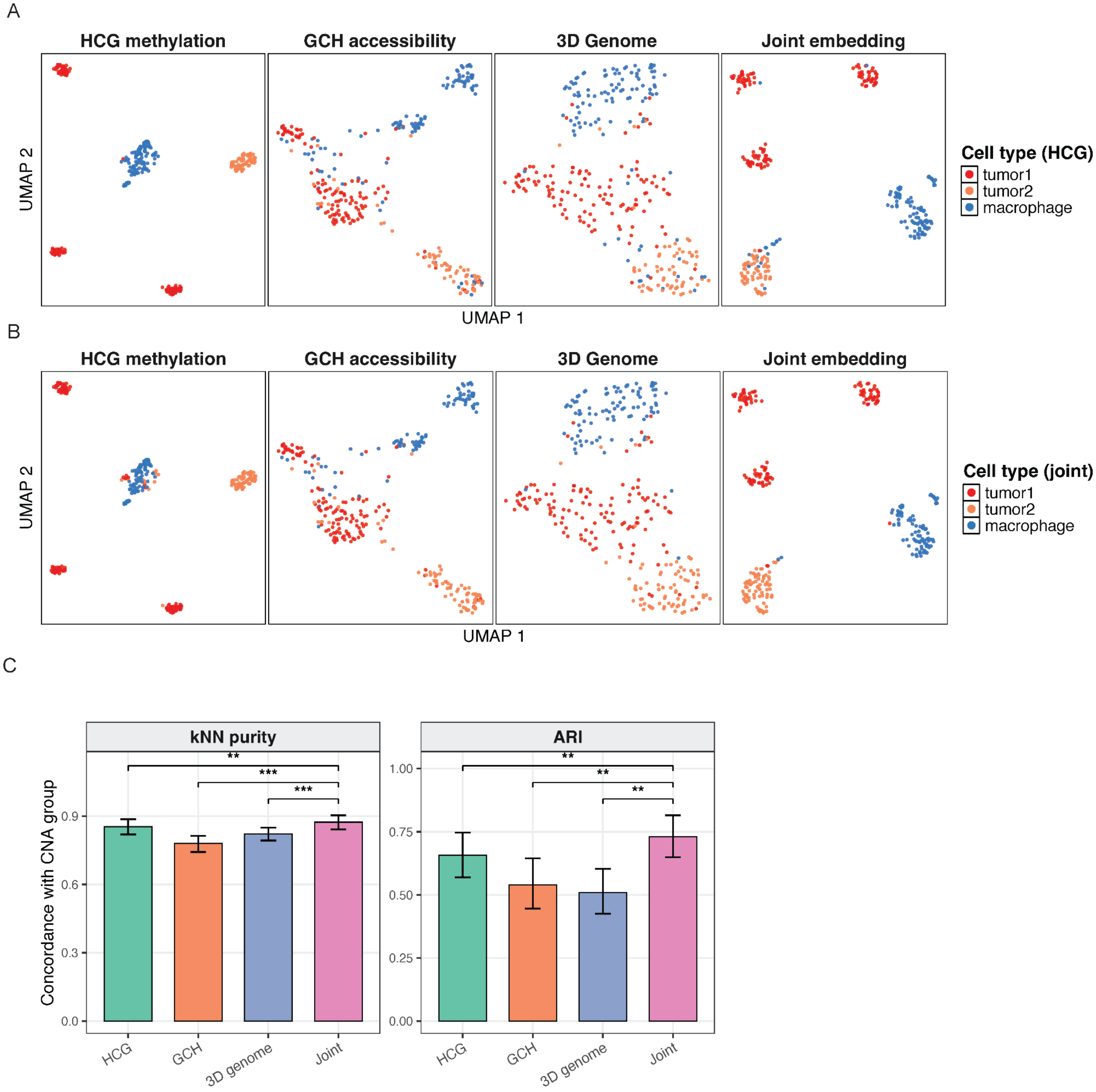



**Supplementary Figure 9. Cell clustering with different modalities and consensus with copy number clustering.** **(A)** UMAP of three modalities and joint embedding with cells colored by clustering using leiden on HCG methylation. **(B)** UMAP of three modalities and joint embedding with cells colored by clustering using leiden on joint embedding. **(C)** Concordance between cluster assignment with unsupervised clustering using three modalities and joint embedding and cluster assignment with copy number analysis (left: KNN purity; right: ARI; *$P < 0.05$, **$P < 0.01$, ***$P < 0.001$).

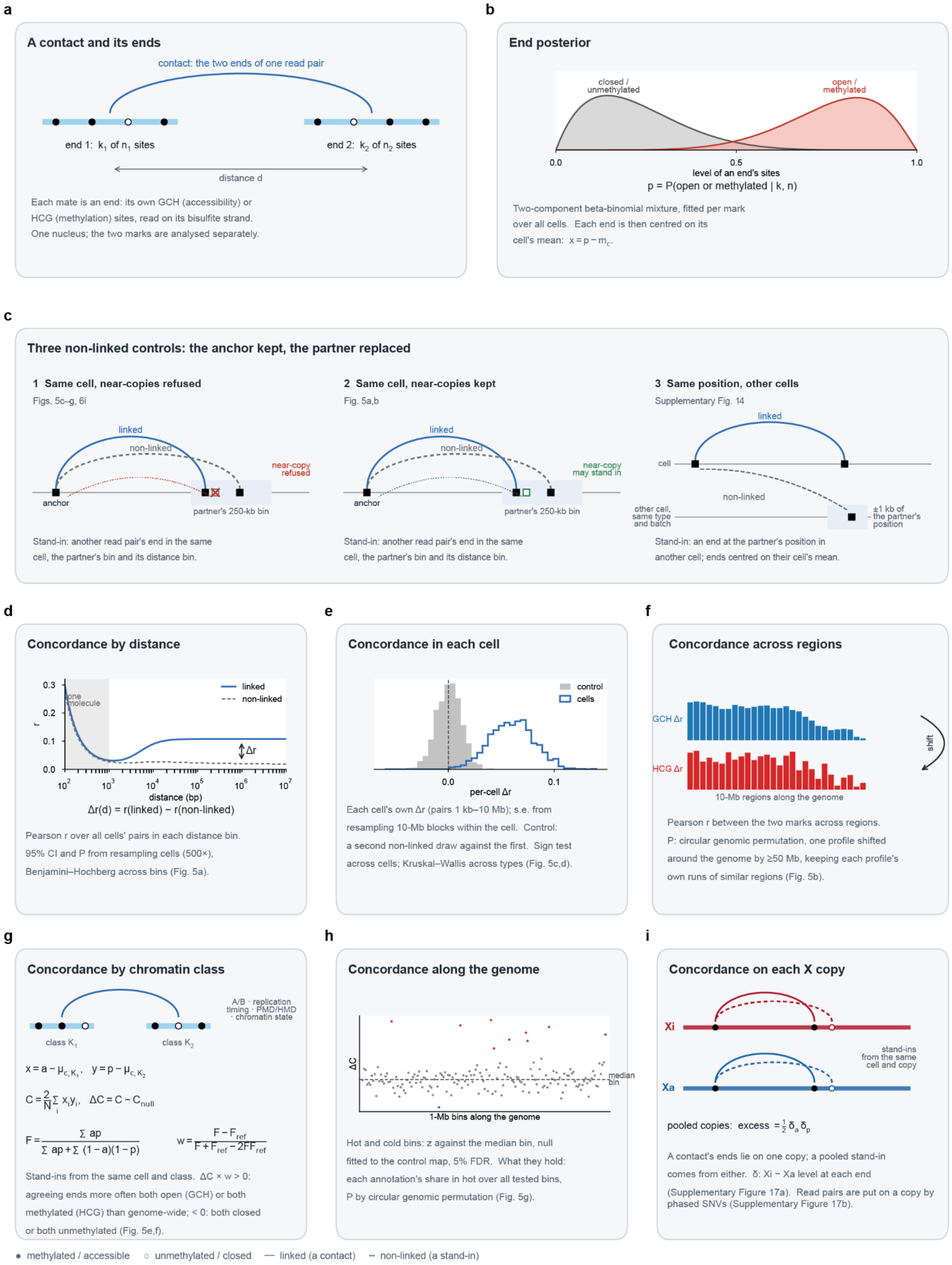

a
A contact and its ends
contact: the two ends of one read pair
end 1: $k_1$ of $n_1$ sites
end 2: $k_2$ of $n_2$ sites
distance d
Each mate is an end: its own GCH (accessibility) or HCG (methylation) sites, read on its bisulfite strand. One nucleus; the two marks are analysed separately.

b
End posterior
closed / unmethylated
open / methylated
0.0
0.5
1.0
level of an end's sites
$p = P(\text{open or methylated} \mid k, n)$
Two-component beta-binomial mixture, fitted per mark over all cells. Each end is then centred on its cell's mean: $x = p - m_c$.

c
Three non-linked controls: the anchor kept, the partner replaced

1 Same cell, near-copies refused
Figs. 5c–g, 6i
linked
non-linked
near-copy refused
anchor
partner's 250-kb bin
Stand-in: another read pair's end in the same cell, the partner's bin and its distance bin.

2 Same cell, near-copies kept
Fig. 5a,b
linked
non-linked
near-copy may stand in
anchor
partner's 250-kb bin
Stand-in: another read pair's end in the same cell, the partner's bin and its distance bin.

3 Same position, other cells
Supplementary Fig. 14
linked
cell
non-linked
other cell, same type and batch
±1 kb of the partner's position
Stand-in: an end at the partner's position in another cell; ends centred on their cell's mean.

d
Concordance by distance
one molecule
linked
non-linked
r
0.3
0.2
0.1
0.0
$\Delta r$
$10^2$
$10^3$
$10^4$
$10^5$
$10^6$
$10^7$
distance (bp)
$\Delta r(d) = r(\text{linked}) - r(\text{non-linked})$
Pearson r over all cells' pairs in each distance bin. 95% CI and P from resampling cells (500×), Benjamini–Hochberg across bins (Fig. 5a).

e
Concordance in each cell
control
cells
0.0
0.1
per-cell $\Delta r$
Each cell's own $\Delta r$ (pairs 1 kb–10 Mb); s.e. from resampling 10-Mb blocks within the cell. Control: a second non-linked draw against the first. Sign test across cells; Kruskal–Wallis across types (Fig. 5c,d).

f
Concordance across regions
GCH $\Delta r$
HCG $\Delta r$
shift
10-Mb regions along the genome
Pearson r between the two marks across regions. P: circular genomic permutation, one profile shifted around the genome by ≥50 Mb, keeping each profile's own runs of similar regions (Fig. 5b).

g
Concordance by chromatin class
A/B · replication timing · PMD/HMD · chromatin state
class $K_1$
class $K_2$
$x = a - \mu_{c,K_1}, \quad y = p - \mu_{c,K_2}$
$C = \frac{2}{N} \sum_i x_i y_i, \quad \Delta C = C - C_{null}$
$F = \frac{\sum ap}{\sum ap + \sum (1-a)(1-p)}$
$w = \frac{F - F_{ref}}{F + F_{ref} - 2FF_{ref}}$
Stand-ins from the same cell and class. $\Delta C \times w > 0$: agreeing ends more often both open (GCH) or both methylated (HCG) than genome-wide; $< 0$: both closed or both unmethylated (Fig. 5e,f).

h
Concordance along the genome
$\Delta C$
median bin
1-Mb bins along the genome
Hot and cold bins: z against the median bin, null fitted to the control map, 5% FDR. What they hold: each annotation's share in hot over all tested bins, P by circular genomic permutation (Fig. 5g).

i
Concordance on each X copy
Xi
Xa
stand-ins from the same cell and copy
pooled copies: excess $= \frac{1}{2} \delta_a \delta_p$
A contact's ends lie on one copy; a pooled stand-in comes from either. $\delta$: Xi − Xa level at each end (Supplementary Figure 17a). Read pairs are put on a copy by phased SNVs (Supplementary Figure 17b).

● methylated / accessible
○ unmethylated / closed
— linked (a contact)
┅ non-linked (a stand-in)

**Supplementary Figure 10. Measuring long-range concordance in single cells.** **a**, Each mate of a read pair is one end; its GCH (accessibility) or HCG (methylation) sites, read on its bisulfite-conversion strand, give $k$ methylated of $n$ informative sites. The two marks are analysed separately. **b**, For each mark, a two-component beta-binomial mixture fitted to the ends of all cells gives each end the posterior probability $p$ that it is open (GCH) or methylated (HCG); posteriors are centred on their cell’s mean. **c**, Each contact (linked pair) is compared with non-linked pairs that keep its anchor end and replace its partner, under three controls. 1, Same cell, near-copies refused (Figs. 5c–g and 6i): the stand-in is an end of another read pair of the same cell, in the partner’s 250-kb bin and distance bin; a stand-in within 1 kb of the partner, or whose own mate lies within 1 kb of the anchor (a near-copy of the contact), is refused. 2, Same cell, near-copies kept (Fig. 5a,b): as 1, but a near-copy may stand in. 3, Same position, other cells (Supplementary Fig. 11): the stand-in is an end within 1 kb of the partner’s position in another cell of the same cell type and batch, each end centred on its own cell’s mean. **d**, Concordance by distance (Fig. 5a): Pearson’s $r$ between the two ends over all cells’ pairs in each distance bin, for linked and non-linked pairs, and their difference $\Delta r$. Below 1 kb most pairs are the two ends of one molecule. **e**, Concordance in each cell (Fig. 5c,d): each cell’s $\Delta r$ over pairs 1 kb–10 Mb, with a standard error from resampling 10-Mb blocks within the cell, against a control comparing a second non-linked draw with the first. **f**, Concordance across 10-Mb regions (Fig. 5b): the two marks’ $\Delta r$ per region, correlated across regions, with $P$ from circularly shifting one profile along the genome. **g**, Concordance by chromatin class (Fig. 5e,f): each end centred on its cell’s mean for its class; $C = (2/N)\Sigma xy$ over contacts; $\Delta C$ against stand-ins of the same class; and the direction weight $w$, which compares the co-open share $F$ of the agreeing mass with the genome-wide share $F_{\text{ref}}$. **h**, Concordance along the genome (Fig. 5g): $\Delta C$ per 1-Mb bin; hot and cold bins against the median bin, with a null fitted to the control map; annotation enrichment of hot bins tested by circular genomic permutation. **i**, Concordance on each X copy: read pairs are assigned to a copy by phased SNVs and each copy is compared with stand-ins from the same cell and copy; pooling the copies adds an expected excess of $½\delta_a\delta_p$ per contact, where $\delta$ is the Xi − Xa level at each end. Schematic; no data are shown.

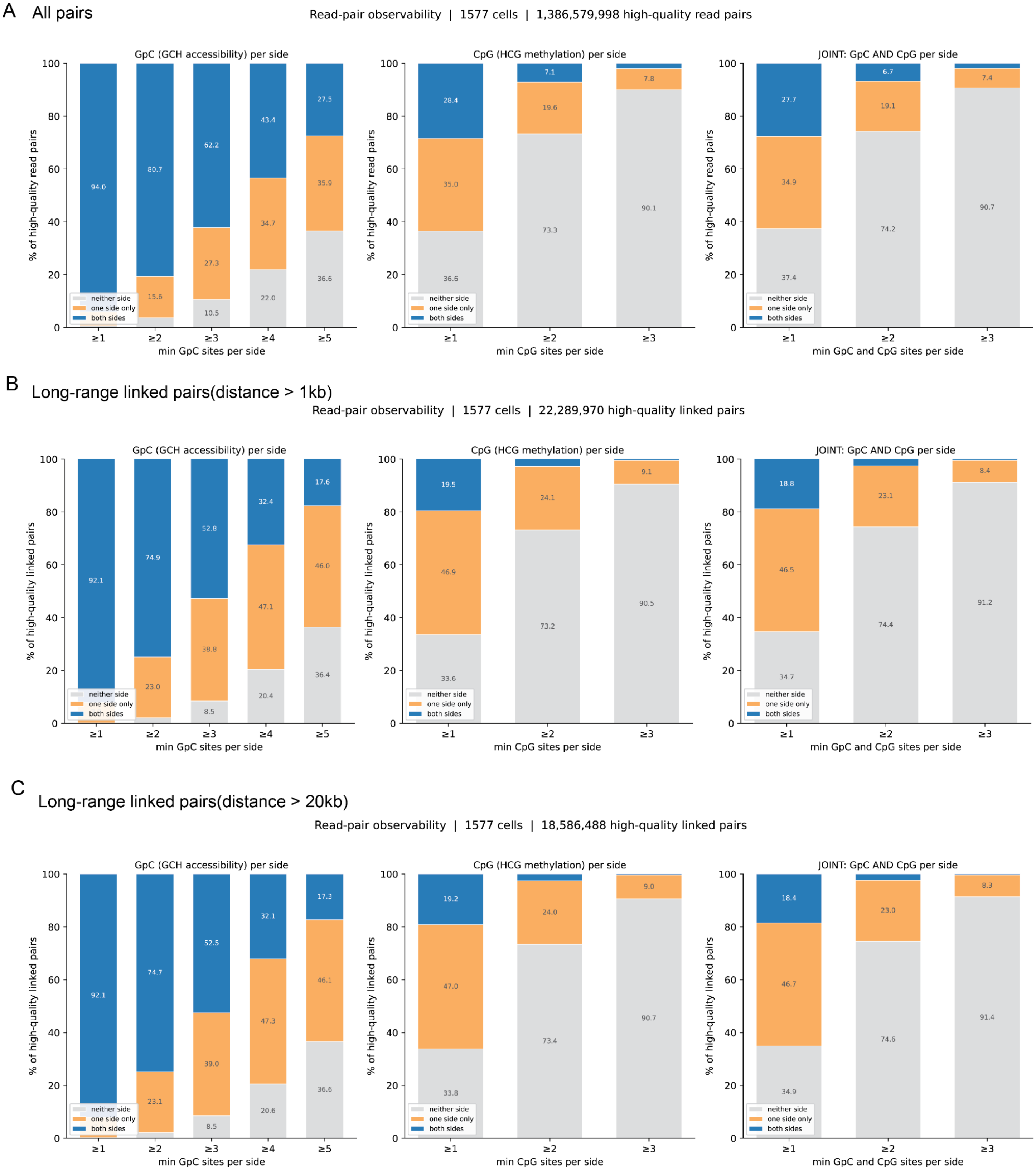


**Supplementary Figure 11. Informative-site content of read pairs at increasing genomic separation.** Fraction of high-quality read pairs in which zero (grey), one (orange), or both (blue) ends contain at least the indicated number of informative cytosines, shown for GpC sites (GCH accessibility; left), CpG sites (HCG methylation; middle), and both contexts jointly (right). Pairs with informative sites on both ends are those usable for joint analysis of chromatin state at interacting loci. Data are from 1,577 mouse cortex cells: **(A)** all high-quality read pairs (n = 1,386,579,998); **(B)** pairs separated by >1 kb (n = 22,289,970); **(C)** pairs separated by >20 kb (n = 18,586,488). Read pairs were retained at MAPQ ≥ 30 after duplicate removal (Methods).

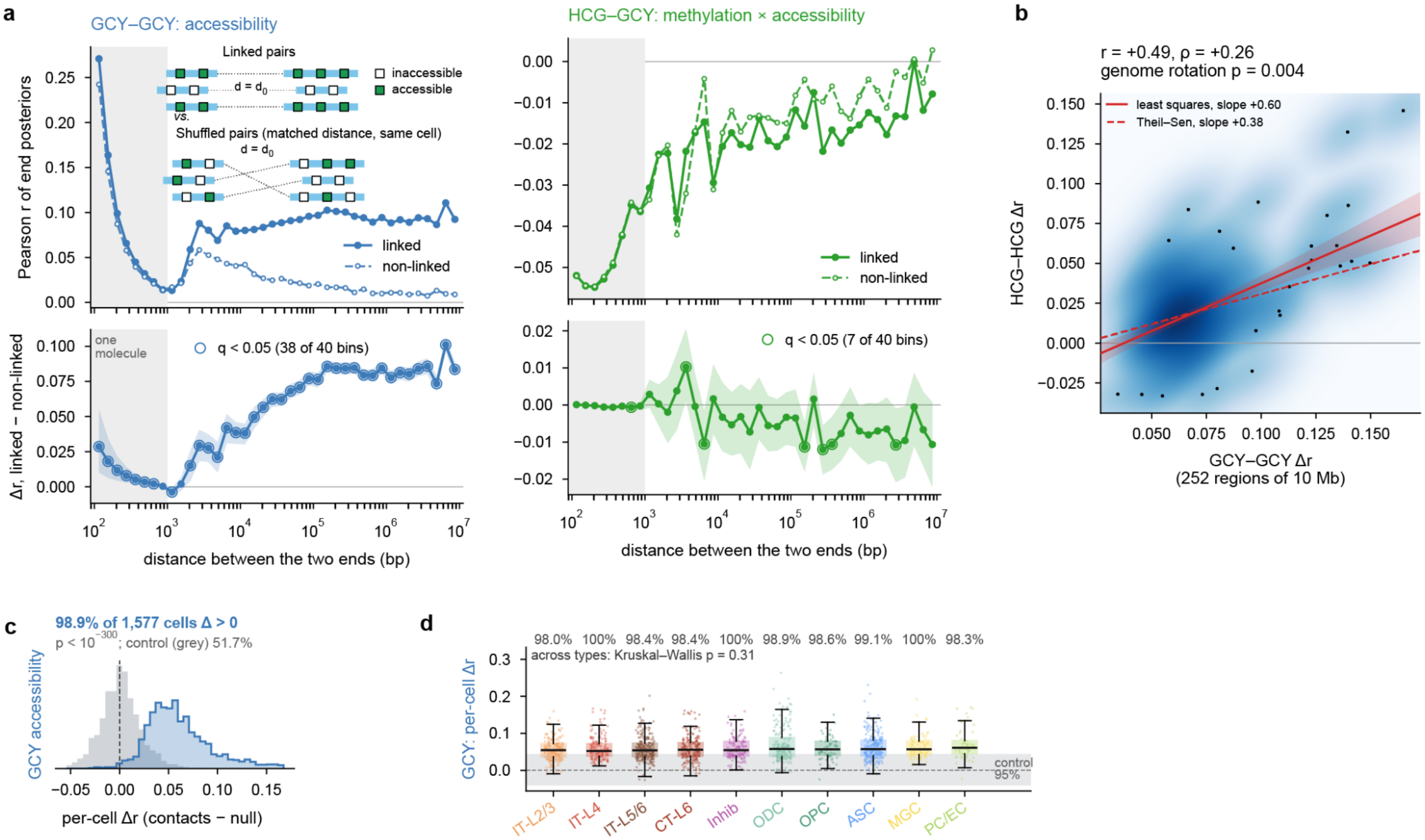


**Supplementary Figure 12. GCY-based accessibility analysis supports pervasive contact-associated concordance in mouse cortical nuclei**. **a,** Distance-dependent epigenetic concordance between physically linked chromatin contact ends and matched nonlinked controls, calculated using GCY (GCC and GCT) sites to measure chromatin accessibility. Top left, Pearson correlations between GCY accessibility posteriors at linked contact ends (solid blue) and nonlinked end pairs matched for genomic distance within the same nucleus (dashed blue). Bottom left, excess concordance ($\Delta r$), defined as the difference between linked and nonlinked correlations, across genomic distances. Positive excess GCY accessibility concordance was detected in 38 of 40 distance bins (FDR-adjusted $q < 0.05$). Right, corresponding correlations and excess concordance between HCG methylation and GCY accessibility at opposite contact ends, with significant differences in 7 of 40 distance bins ($q < 0.05$). Shaded regions indicate short genomic distances, where local correlations within individual DNA molecules may contribute to the observed signal. **b,** Regional association between excess GCY accessibility concordance (GCY–GCY $\Delta r$) and excess HCG methylation concordance (HCG–HCG $\Delta r$) across 252 nonoverlapping 10-Mb genomic regions. Each point represents a genomic region. The association was positive (Pearson's $r = 0.49$, Spearman's $\rho = 0.26$, circular genomic permutation test $P = 0.004$). Solid and dashed red lines indicate ordinary least-squares and Theil–Sen regression fits, with slopes of 0.60 and 0.38, respectively. Blue shading represents the regional point-density distribution. **c,** Distribution of per-nucleus excess GCY accessibility concordance ($\Delta r$) across 1,577 mouse cortical nuclei (blue), compared with the corresponding matched-control distribution (gray). Positive excess concordance was observed in 98.9% of nuclei, compared with 51.7% for controls (one-sided sign-test $P < 10^{-300}$). **d,** Per-nucleus excess GCY accessibility concordance across the ten cortical cell populations identified by joint multiomic integration. Boxplots show the distributions of $\Delta r$ within each population, with individual nuclei overlaid. The percentage of nuclei with positive $\Delta r$ is indicated above each population, and the corresponding percentage for the control distribution is shown below. Positive excess concordance was observed in 98.0–100% of nuclei across cell populations. No significant difference in $\Delta r$ was detected among the ten populations (Kruskal–Wallis $P = 0.31$). The horizontal reference line indicates the 95th percentile of the matched-control distribution.

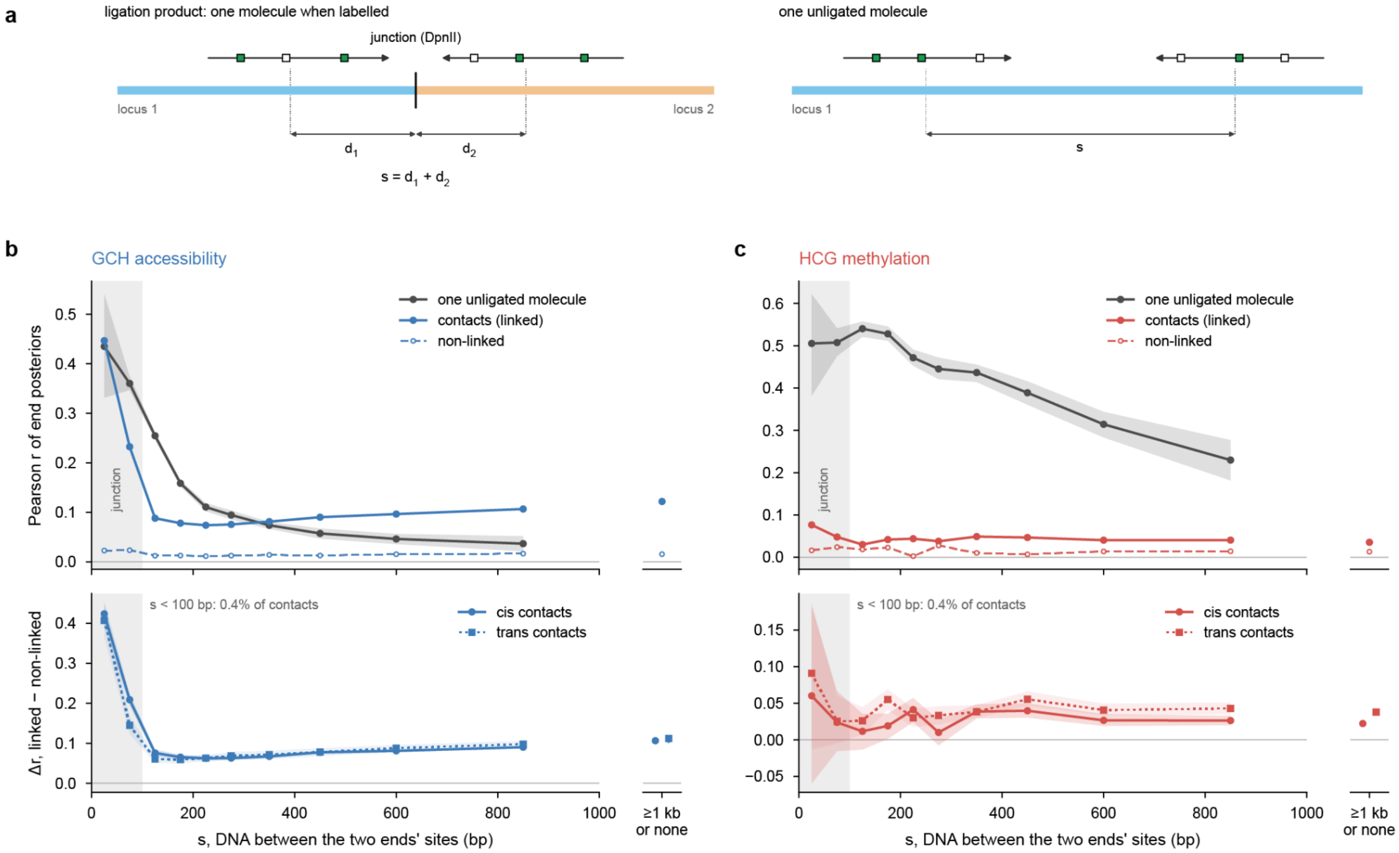


**Supplementary Figure 13.** Junction-distance analysis distinguishes localized post-ligation accessibility effects from pervasive contact-associated epigenetic concordance. **a,** Schematic of genomic separation between informative cytosine sites along ligated and unligated DNA molecules. Because M.CviPI labeling is performed after proximity ligation, the two ends of a captured chromatin contact are part of a single DNA molecule during accessibility labeling. For ligated contacts, the molecular separation $s$ between informative sites is defined as the sum of their distances to the ligation junction ($d_1 + d_2$), identified using the DpnII restriction site in the 3′ direction of each read. For unligated molecules, $s$ represents the separation between informative sites along the same DNA molecule. **b,** GCH-derived chromatin accessibility concordance as a function of molecular separation $s$, calculated from 10.8 million chromatin contacts spanning at least 10 kb across 1,577 mouse cortical nuclei. Top, Pearson correlation between accessibility posteriors at the two ends of unligated molecules (gray), physically linked contact ends (blue), and matched nonlinked control pairs (dashed blue). Bottom, excess accessibility concordance (Δr), calculated as the difference between linked and matched nonlinked correlations, shown separately for cis and trans contacts. Accessibility correlation along unligated molecules decreases sharply with increasing separation, whereas contact-associated excess concordance persists across junction distances. The shaded region denotes junction-proximal separations below 100 bp, representing approximately 0.4% of contacts. The rightmost category includes contacts with $s \geq 1$ kb or without an identifiable nearby junction. **c,** Corresponding analysis of endogenous HCG DNA methylation. Top, Pearson correlation between methylation posteriors at informative sites along unligated molecules, physically linked contact ends, and matched nonlinked control pairs. Bottom, excess methylation concordance (Δr) for cis and trans contacts. Unlike GCH accessibility, HCG methylation does not exhibit a pronounced junction-proximal increase in concordance, while positive contact-associated excess methylation concordance persists across molecular separations. Shaded regions and distance categories are defined as in **b**.

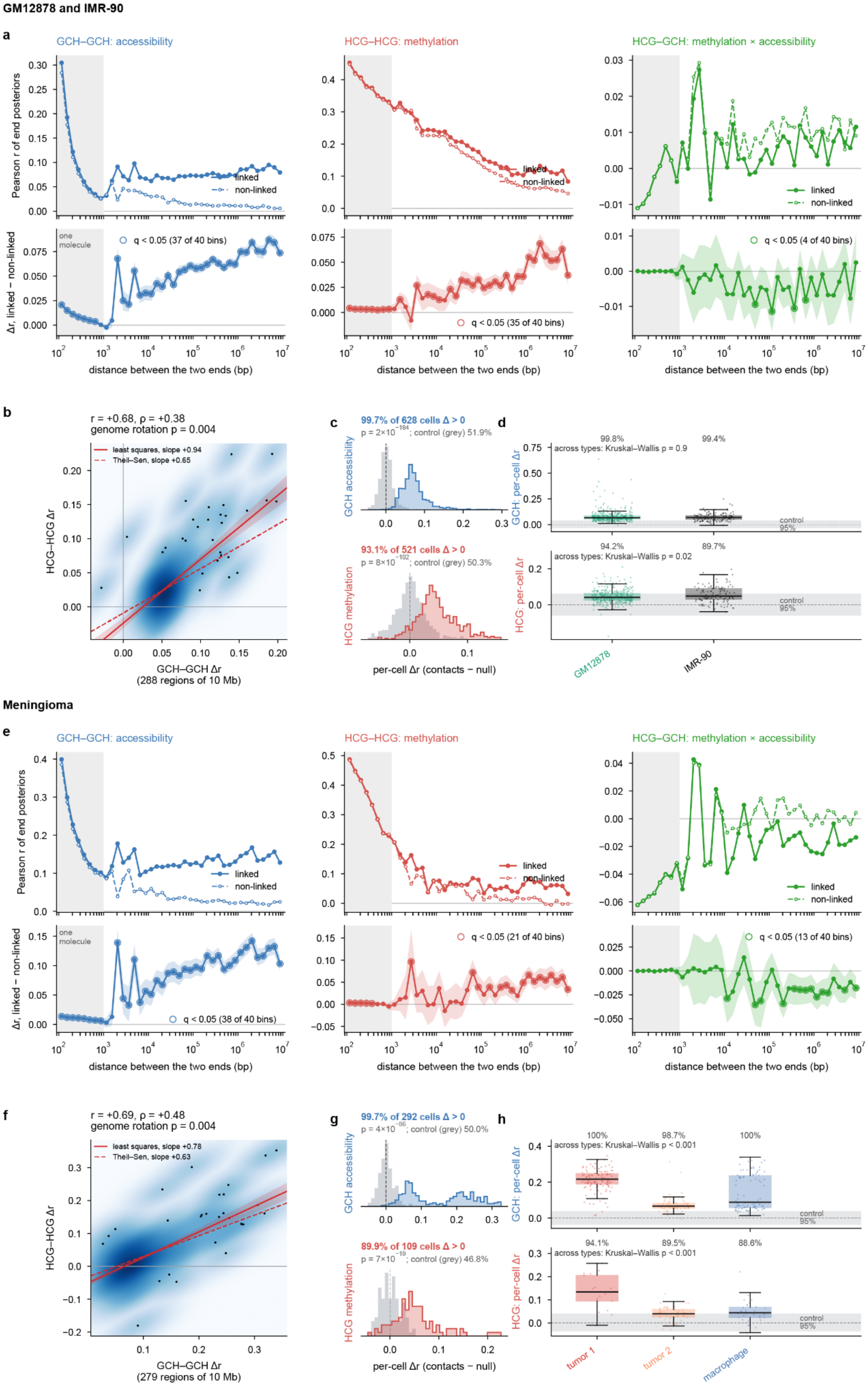

GM12878 and IMR-90
a
GCH–GCH: accessibility
Pearson r of end posteriors
0.30 0.25 0.20 0.15 0.10 0.05 0.00
linked
non-linked
Δr, linked − non-linked
0.075 0.050 0.025 0.000
one molecule
q < 0.05 (37 of 40 bins)
$10^2$ $10^3$ $10^4$ $10^5$ $10^6$ $10^7$
distance between the two ends (bp)
HCG–HCG: methylation
0.4 0.3 0.2 0.1 0.0
linked
non-linked
0.075 0.050 0.025 0.000
q < 0.05 (35 of 40 bins)
$10^2$ $10^3$ $10^4$ $10^5$ $10^6$ $10^7$
distance between the two ends (bp)
HCG–GCH: methylation × accessibility
0.03 0.02 0.01 0.00 −0.01
linked
non-linked
0.01 0.00 −0.01
q < 0.05 (4 of 40 bins)
$10^2$ $10^3$ $10^4$ $10^5$ $10^6$ $10^7$
distance between the two ends (bp)
b
r = +0.68, ρ = +0.38
genome rotation p = 0.004
least squares, slope +0.94
Theil–Sen, slope +0.65
HCG–HCG Δr
0.20 0.15 0.10 0.05 0.00
0.00 0.05 0.10 0.15 0.20
GCH–GCH Δr
(288 regions of 10 Mb)
c
99.7% of 628 cells Δ > 0
$p = 2×10^{-184}$; control (grey) 51.9%
GCH accessibility
0.0 0.1 0.2 0.3
93.1% of 521 cells Δ > 0
$p = 8×10^{-102}$; control (grey) 50.3%
HCG methylation
0.0 0.1
per-cell Δr (contacts − null)
d
99.8% 99.4%
across types: Kruskal–Wallis p = 0.9
GCH: per-cell Δr
0.75 0.50 0.25 0.00
control 95%
94.2% 89.7%
across types: Kruskal–Wallis p = 0.02
HCG: per-cell Δr
0.2 0.0
control 95%
GM12878
IMR-90
Meningioma
e
GCH–GCH: accessibility
Pearson r of end posteriors
0.4 0.3 0.2 0.1 0.0
linked
non-linked
Δr, linked − non-linked
0.15 0.10 0.05 0.00
one molecule
q < 0.05 (38 of 40 bins)
$10^2$ $10^3$ $10^4$ $10^5$ $10^6$ $10^7$
distance between the two ends (bp)
HCG–HCG: methylation
0.5 0.4 0.3 0.2 0.1 0.0
linked
non-linked
0.15 0.10 0.05 0.00 −0.05
q < 0.05 (21 of 40 bins)
$10^2$ $10^3$ $10^4$ $10^5$ $10^6$ $10^7$
distance between the two ends (bp)
HCG–GCH: methylation × accessibility
0.04 0.02 0.00 −0.02 −0.04 −0.06
linked
non-linked
0.025 0.000 −0.025 −0.050
q < 0.05 (13 of 40 bins)
$10^2$ $10^3$ $10^4$ $10^5$ $10^6$ $10^7$
distance between the two ends (bp)
f
r = +0.69, ρ = +0.48
genome rotation p = 0.004
least squares, slope +0.78
Theil–Sen, slope +0.63
HCG–HCG Δr
0.3 0.2 0.1 0.0 −0.1 −0.2
0.1 0.2 0.3
GCH–GCH Δr
(279 regions of 10 Mb)
g
99.7% of 292 cells Δ > 0
$p = 4×10^{-86}$; control (grey) 50.0%
GCH accessibility
0.0 0.1 0.2 0.3
89.9% of 109 cells Δ > 0
$p = 7×10^{-19}$; control (grey) 46.8%
HCG methylation
0.0 0.1 0.2
per-cell Δr (contacts − null)
h
100% 98.7% 100%
across types: Kruskal–Wallis p < 0.001
GCH: per-cell Δr
0.4 0.2 0.0
control 95%
94.1% 89.5% 88.6%
across types: Kruskal–Wallis p < 0.001
HCG: per-cell Δr
0.3 0.2 0.1 0.0
control 95%
tumor 1
tumor 2
macrophage

**Supplementary Figure 14. Pervasive contact-associated epigenetic concordance in human cell lines and primary meningiomas. a,** Distance-dependent epigenetic concordance in 628 GM12878 and IMR-90 nuclei. Top, Pearson correlations between posterior epigenetic states at physically linked contact ends (solid lines) and matched nonlinked end pairs (dashed lines) across genomic distances, shown for GCH–GCH chromatin accessibility (blue), HCG–HCG DNA methylation (red) and HCG–GCH cross-modality associations (green). Bottom, excess concordance ($\Delta r$), defined as the difference between linked and nonlinked correlations. Significant excess concordance was detected in 37 of 40 accessibility bins, 35 of 40 methylation bins and 4 of 40 cross-modality bins (FDR-adjusted $q < 0.05$). Shaded regions denote short genomic distances where within-molecule correlations may contribute. **b,** Regional association between excess accessibility concordance (GCH–GCH $\Delta r$) and excess methylation concordance (HCG–HCG $\Delta r$) across 288 nonoverlapping 10-Mb genomic regions in the combined cell-line dataset. Each point represents a region. Pearson's $r = 0.68$, Spearman's $\rho = 0.38$ and genome-rotation permutation $P = 0.004$. Solid and dashed regression lines represent ordinary least-squares and Theil–Sen fits, respectively, with slopes of 0.94 and 0.65. Blue shading indicates regional point density. **c,** Distributions of per-nucleus excess accessibility concordance (blue, 628 nuclei) and excess methylation concordance (red, 521 evaluable nuclei) in GM12878 and IMR-90 cells. Positive $\Delta r$ was observed in 99.7% of nuclei for accessibility (one-sided sign-test $P = 2 \times 10^{-184}$) and 93.1% for methylation ($P = 8 \times 10^{-102}$). Gray histograms show the corresponding negative-control distributions, in which 51.9% and 50.3% of nuclei, respectively, had positive values. **d,** Per-nucleus excess accessibility (top) and methylation (bottom) concordance in GM12878 and IMR-90 cells. Individual nuclei are overlaid on the population distributions. Positive accessibility concordance was observed in 99.8% of GM12878 and 99.4% of IMR-90 nuclei, without a detectable difference between cell lines (Kruskal–Wallis $P = 0.90$). Positive methylation concordance was observed in 94.2% and 89.7% of evaluable nuclei, respectively, with a difference in magnitude between cell lines (Kruskal–Wallis $P = 0.02$). Gray horizontal bands indicate the 95% range of the negative-control distribution. **e,** Distance-dependent epigenetic concordance in 292 nuclei from two primary human meningiomas, analyzed as in **a**. Significant excess concordance was detected in 38 of 40 accessibility bins, 21 of 40 methylation bins and 13 of 40 cross-modality bins ($q < 0.05$). **f,** Regional association between excess accessibility and methylation concordance across 279 nonoverlapping 10-Mb genomic regions in the meningioma dataset. Pearson's $r = 0.69$, Spearman's $\rho = 0.48$ and genome-rotation permutation $P = 0.004$. Ordinary least-squares and Theil–Sen slopes were 0.78 and 0.63, respectively. **g,** Distributions of per-nucleus excess accessibility concordance (292 nuclei) and methylation concordance (109 evaluable nuclei) in meningiomas, analyzed as in **c**. Positive $\Delta r$ was observed in 99.7% of nuclei for accessibility (one-sided sign-test $P = 4 \times 10^{-86}$) and 89.9% for methylation ($P = 7 \times 10^{-19}$). The corresponding proportions in the negative-control distributions were 50.0% and 46.8%. **h,** Per-nucleus excess accessibility (top) and methylation (bottom) concordance across three meningioma-associated cell populations, labeled tumor 1, tumor 2 and macrophage in the figure. Positive accessibility concordance was observed in 100%, 98.7% and 100% of nuclei, respectively. Positive methylation concordance was observed in 94.1%, 89.5% and 88.6% of evaluable nuclei. Concordance magnitudes differed among populations for both accessibility and methylation (Kruskal–Wallis $P < 0.001$ for each). Gray horizontal bands indicate the 95% range of the corresponding negative-control distributions.

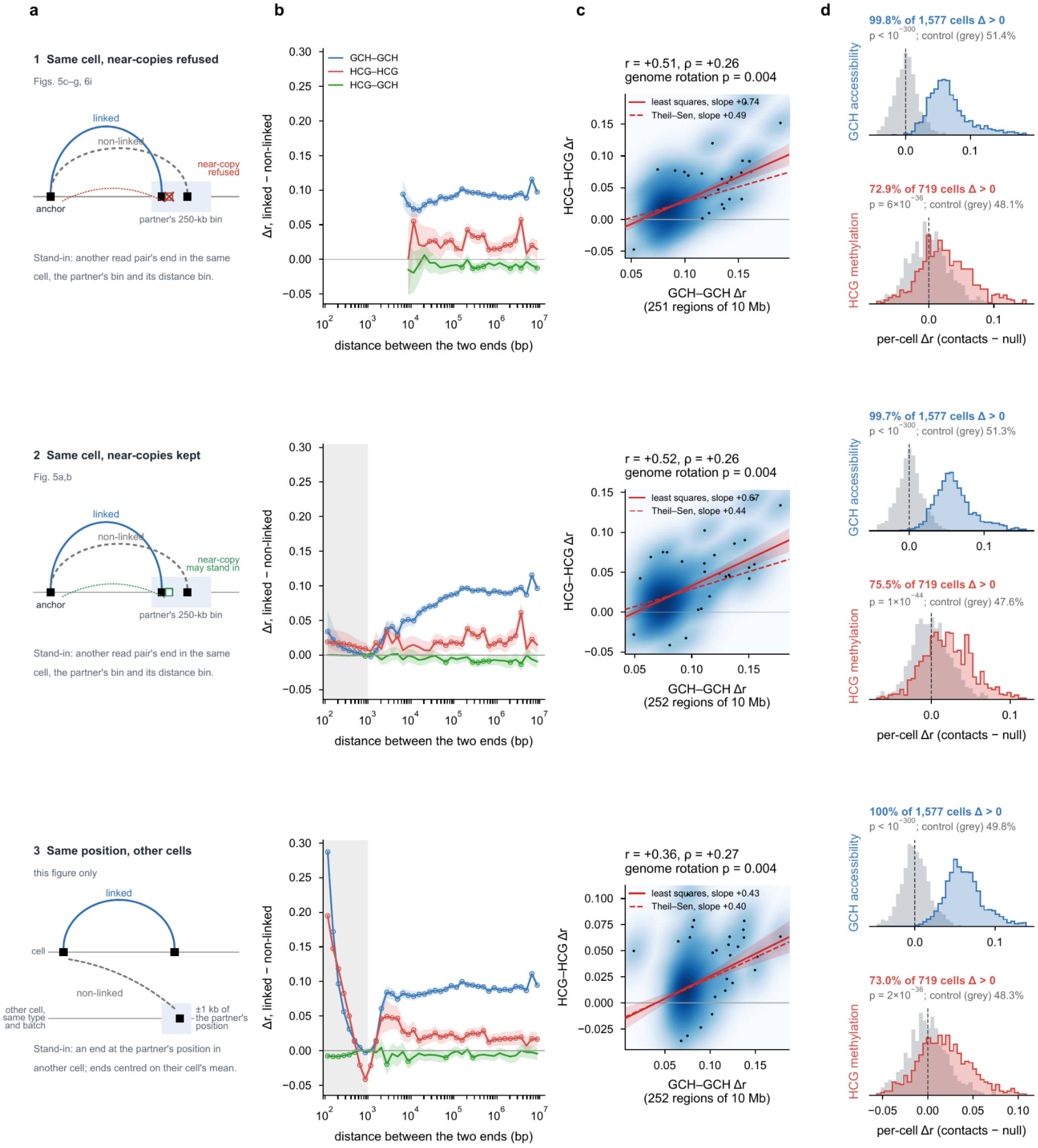



**Supplementary Figure 15. Long-range concordance under three non-linked controls.** Fig. 5a–c recomputed under each non-linked control of Supplementary Fig. 10c, one row per control. Each control keeps the anchor end of a contact and replaces its partner with a stand-in: 1, an end of another read pair of the same cell, in the partner’s 250-kb bin and distance bin, with near-copies of the contact refused (a stand-in within 1 kb of the partner, or whose own mate lies within 1 kb of the anchor; Figs. 5c–g and 6i); 2, the same with near-copies allowed (Fig. 5a,b); 3, an end within 1 kb of the partner’s position from another cell of the same cell type and experimental batch, with each end centred on its own cell’s mean and each non-linked pair counted at the distance of the contact it stands in for. **a**, The control. **b**, $\Delta r$, linked minus non-linked, by distance for GCH–GCH, HCG–HCG and HCG–GCH, on one scale for all rows. Bands, 95% confidence intervals from resampling cells; rings, $q < 0.05$ (two-sided bootstrap test over cells for each distance bin; Benjamini–Hochberg across all bins and the three measures). Grey shading, below 1 kb, where most pairs come from one molecule. Under control 1, bins are drawn where at least 10% of linked pairs found a stand-in. Under control 3, below about 2 kb the 1-kb window around the partner is as wide as the separation itself, so a stand-in often lies closer to the anchor than the partner does and $\Delta r$ there is not distance-matched (methylation $\Delta r$ dips below zero at 0.6–1.3 kb). **c**, HCG–HCG against GCH–GCH $\Delta r$ in regions of 10 Mb (contacts 1 kb to 10 Mb). $P$, two-sided circular genomic permutation test of Pearson’s $r$, in which one mark’s regional profile is circularly shifted along the genome against the other. **d**, Per-cell $\Delta r$ (contacts ≥1 kb) for GCH and HCG; grey, the control (a second non-linked draw minus the first). $P$, one-sided exact binomial sign test of whether more than half of cells have $\Delta r > 0$. Beyond 10 kb, the median accessibility $\Delta r$ was 0.07–0.09 and methylation $\Delta r$ 0.01–0.03 under every control; the regions correlated at $r = 0.51$, 0.52 and 0.36 (circular genomic permutation test $P = 0.004$ each); and 99.7–100% of cells were positive for accessibility and 73–76% for methylation.

.

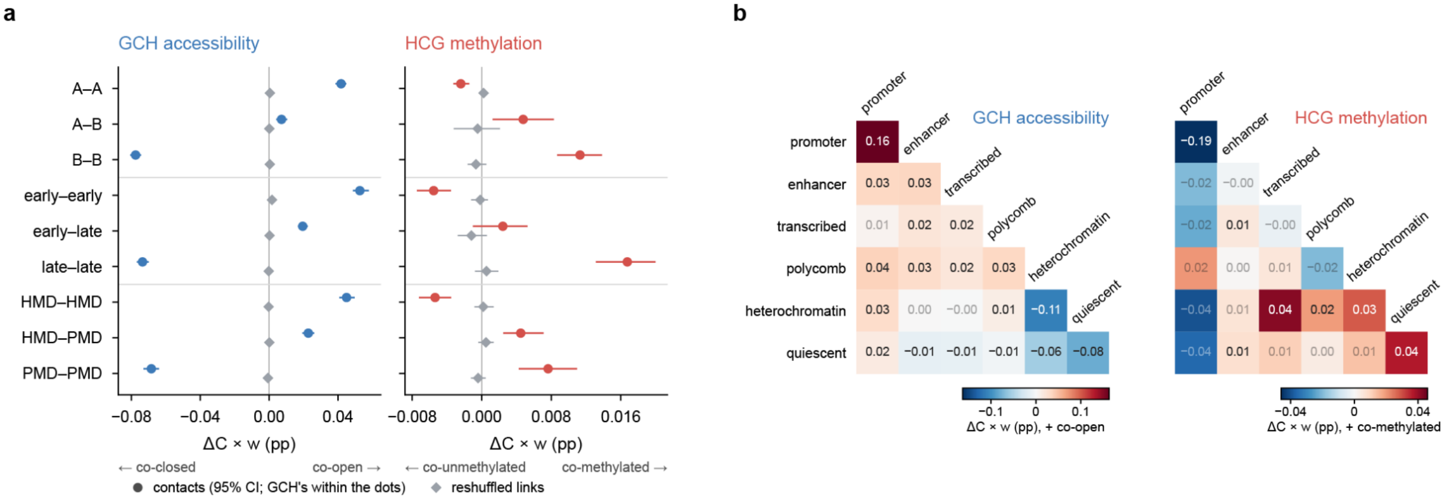



**Supplementary Figure 16. Figure 5 panels under the other within-cell control.** a, b, As Fig. 5e and f, but with near-copies kept among the reshuffled links (control 2, as in Fig. 5a,b). More contacts then find a stand-in (for accessibility, 44–60% per class pair against 19–44%, and 31–34% at promoters against 1–3%), and $\Delta C$ is about half as large for accessibility (0.51–0.91 pp against 0.97–1.56 pp) and a quarter as large for methylation. Accessibility keeps its directions: co-open in A–A, early–early and HMD–HMD pairs ($\Delta C \times w$ +0.04 to +0.05 pp), co-closed in B–B, late–late and PMD–PMD pairs (−0.07 to −0.08 pp) and among heterochromatin and quiescent chromatin (−0.06 to −0.11 pp), though active-state pairs lean co-open far less (enhancer–promoter +0.03 against +0.52 pp). Methylation’s directions do not all hold: heterochromatin–heterochromatin pairs lean co-methylated (+0.03 pp, against −0.16 with near-copies refused), as do B–B and late–late pairs (+0.01 and +0.02 pp).

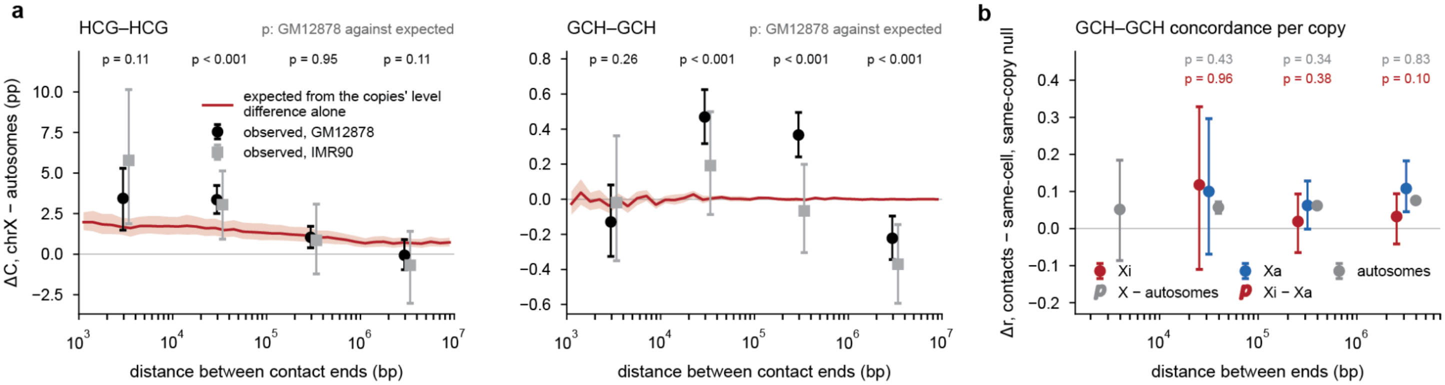



**Supplementary Figure 17. Baseline allele-specific epigenetic differences and contact-associated concordance on chromosome X.** a, Excess epigenetic concordance on chromosome X relative to autosomes ($\Delta C$, percentage points) as a function of genomic distance for HCG–HCG methylation (left) and GCH–GCH accessibility (right). Observed values are shown for GM12878 (black) and IMR-90 (grey). The red line and shaded band indicate the expected chromosome X concordance excess arising from differences in baseline epigenetic levels between Xi and Xa alone, without additional contact-associated coordination. P values compare the observed concordance excess in GM12878 with the expected excess using two-sided z-tests, with standard errors estimated by independently resampling cells for the observed values and 5-Mb genomic blocks of phased SNPs for the expected values. The two sources of uncertainty were combined assuming independence. b, Allele-specific GCH–GCH accessibility concordance in GM12878 cells. Excess contact-associated concordance ($\Delta r$) was calculated as the difference in Pearson correlation between linked contact ends and matched nonlinked controls drawn from the same nucleus and X-chromosome copy. Results are shown separately for Xi (red), Xa (blue) and autosomes (grey) across genomic-distance bins. Empty positions indicate insufficient allele-resolved contacts with suitable matched controls. Grey P values compare chromosome X with autosomes, whereas red P values compare Xi with Xa. All P values were calculated using two-sided bootstrap tests with cells resampled jointly across chromosome copies. Error bars and shaded bands indicate 95% confidence intervals estimated by bootstrap resampling of cells (a, observed values, and b) or 5-Mb genomic blocks of phased SNPs (a, expected values).

### Supplementary Tables

*Supplementary Tables 1–7 are provided in a separate Excel workbook, with one worksheet per table.*

**Supplementary Table 1. Comparison of methods jointly profiling 3D genome contacts and epigenetic modalities.** Comparison of selected published technologies and scNOMe-HiC. Columns indicate profiling resolution, measurement of 3D genome contacts, endogenous CpG methylation and chromatin accessibility, additional modalities, the ability to measure both endogenous CpG methylation and GpC accessibility at the two ends of individual chromatin-contact molecules, and the corresponding reference. A positive entry in the contact-end measurement column indicates molecularly linked detection of both epigenetic marks but does not necessarily imply single-cell resolution. Bulk NOMe-HiC and 3DRAM-seq provide both measurements on contact molecules without resolving individual nuclei, whereas scNOMe-HiC enables these measurements in single nuclei. GpC footprinting measures accessibility through exogenous M.CviPI methyltransferase labeling and differs from ATAC-based accessibility profiling. The table includes representative related technologies and is not intended as an exhaustive survey.

**Supplementary Table 2. Sequencing and quality-control metrics for individual GM12878 nuclei.** Per-nucleus sequencing and quality-control metrics for 188 GM12878 nuclei, of which 180 passed quality-control filtering and were retained for downstream analysis. Columns report total sequenced fragments, uniquely mapped fragments at MAPQ ≥ 30 and their percentage, deduplicated contacts at MAPQ ≥ 30, cis contacts, cis contacts spanning more than 1 kb and their percentage, trans contacts and their percentage, trans-to-cis contact ratio, informative HCG sites for endogenous CpG methylation, WCG sites, informative GCH sites for chromatin accessibility, non-CpG methylation percentages on chromosomes M and 21, and QC retention status. Non-CpG methylation measurements provide estimates of incomplete bisulfite conversion.

**Supplementary Table 3. Published single-cell datasets used for benchmarking scNOMe-HiC.** Summary of previously published single-cell datasets used to compare DNA methylation, chromatin accessibility and 3D genome contact recovery with scNOMe-HiC (Fig. 1b–d and Supplementary Fig. 1). For each dataset, the table provides the technology, source publication and DOI, reference genome assembly, cell type or tissue, measured modalities, number of cells or valid barcodes included in the comparison, and GEO accession or associated repository identifier. The GM12878 scNOMe-HiC dataset generated in this study is included as a reference.

**Supplementary Table 4. Sequencing and quality-control metrics for individual nuclei in the GM12878 and IMR-90 mixture.** Per-nucleus sequencing and quality-control metrics for 639 nuclei generated across five library batches, of which 441 passed quality-control filtering and were retained for downstream analysis. Metrics include uniquely mapped fragments, deduplicated and cis/trans chromatin contacts, informative HCG and GCH sites, non-CpG methylation on chromosomes M and 21, and QC retention status. Column definitions follow Supplementary Table 2, except that WCG site counts are not included.

**Supplementary Table 5. Sequencing and quality-control metrics for individual mouse cortex nuclei.** Per-nucleus sequencing and quality-control metrics for 1,638 nuclei obtained from two biological replicates of mouse cortex, of which 1,577 passed quality-control filtering and were retained for downstream analysis. Metrics include sequencing depth, mapping efficiency, deduplicated and cis/trans contacts, informative HCG and GCH sites, non-CpG methylation on chromosomes M and 19, and QC retention status. Column definitions follow Supplementary Table 2, except that WCG site counts are not included and chromosome 19 replaces chromosome 21 for the nuclear non-CpG methylation measurement.

**Supplementary Table 6. Sequencing and quality-control metrics for individual primary meningioma nuclei.** Per-nucleus sequencing and quality-control metrics for 348 nuclei obtained from two primary human meningioma specimens, with each specimen processed on two library plates. A total of 294 nuclei passed the quality-control criteria recorded in this table. Columns report sample and plate identifiers, sequencing depth, mapping efficiency, deduplicated and cis/trans chromatin contacts, informative HCG and GCH sites, non-CpG methylation on chromosomes M and 21, and QC retention status. Column definitions follow Supplementary Table 2, except that WCG site counts are not included. The Batch (sample_plate) column identifies the corresponding specimen and library plate.

**Supplementary Table 7. Reference genomes, genomic annotations and publicly available datasets used in this study.** Summary of external genomic resources used for read alignment, allele-specific analysis, cell-type characterization, epigenetic annotation and benchmarking. Resources include human and mouse reference genomes, phased genetic variants and haplotypes, gene and regulatory-element annotations, chromatin-state and replication-timing annotations, reference methylation atlases, and previously published epigenomic and chromatin conformation datasets. For each resource, the table provides its category, dataset name, organism or cell type, genome assembly, source, accession or filename, download URL, application within this study, reference and DOI where available. Published single-cell benchmarking datasets are detailed separately in Supplementary Table 3.
